# Homology to bacterial immunity enables systematic discovery of eukaryotic immune genes

**DOI:** 10.64898/2026.12.01.770533

**Authors:** Hugo Vaysset, Matthieu Haudiquet, Xavier Lahaye, Jessie Kulsuptrakul, Alexandre Hervé, Florian Tesson, Jason Ecard, de Almeida João Paulo Pereira, Virginie Borges Cardoso, Erika Larrahondo-Rodríguez, Olivier Reynard, Yann Aquino, Lluís Quintana-Murci, François Rousset, Lucie Etienne, Carine Meignin, Jean-Luc Imler, Nicolas Manel, Jean Cury, Enzo Poirier, Aude Bernheim

## Abstract

Bacterial genomics has revealed a vast diversity of antiphage systems, several of which were shown to be homologous to eukaryotic immune proteins. Here, we ask whether this evolutionary relationship between immune systems across domains of life extends beyond the currently known examples and can be used to systematically discover candidate immune genes in eukaryotes. We introduce the ancestral immune score to quantify the degree to which a eukaryotic protein is built from domain families specific to bacterial immunity. We show that high-scoring proteins are enriched for immune functions in both humans and plants, and are preferentially induced during viral stimulation of human immune cells. An experimental screen revealed that selected candidates modulate immune programs in human cells, including interferon activation and antiviral activity. We further characterize three ancestral immune domains: TPR-S, MIT-C, Patatin. Extending this approach across eukaryotes, we develop AncestralImmuneFinder, a software to systematically detect proteins carrying domains shared between bacterial and eukaryotic immunity, uncovering a widespread reservoir of candidate immune genes across eukaryotes. Together, these findings establish the evolutionary link to bacterial antiphage immunity as a systematic framework for discovering eukaryotic immune genes and suggest that conserved immune-associated protein domains have provided recurring building blocks for immunity across the tree of life.

---

Pathogen infection is a pervasive selective pressure for organisms across the tree of life, driving the evolution of immune mechanisms, including antiphage systems in bacteria, innate immunity in animals, and resistance pathways in plants (*1–3*). These immune systems have often been studied as distinct biological entities, reinforcing the view that bacterial, plant and animal immunity rely on fundamentally different mechanisms (*4–6*). Over the past decade, this view has been transformed by the realization that key protein components of eukaryotic multicellular immune systems likely originated in prokaryotic immune systems (*7–9*). For instance, cGAS, first identified in humans in 2013 as a cytosolic DNA sensor of innate immunity, was later shown to have bacterial antiphage homologs functioning in immunity within the cyclic oligonucleotide-based antiphage system (CBASS) (*10–12*). What were initially perceived as isolated cases have now expanded to more than ten examples of conserved immune proteins across domains of life including TIR, STING, gasdermins, nucleotide-binding domain leucine-rich repeats proteins (NLRs), Argaunotes (Agos), viperins, Schlafen (*10*, *13–21*). To describe this phenomenon, we introduced the concept of ancestral immunity, referring to protein domains conserved across domains of life, that play an immune role in both prokaryotes and eukaryotes (*9*). Importantly, ancestral immune domains are not necessarily ubiquitous and can be sparsely distributed across both prokaryotic and eukaryotic genomes (*9*, *22*). The overall extent of ancestral immunity, e.g. the repertoire of shared protein domains between prokaryotic and eukaryotic immunity, remains unknown.

Ancestral immune domains have largely been uncovered by discovering bacterial antiphage homologs of known eukaryotic immune genes. This includes the STAND NTPase domain found in NLRs (*17*, *23*), gasdermins (*18*), and TIR domains (*15*, *24*), which are central mediators of mammalian innate immunity. More recently, the reverse approach has proven effective, with novel eukaryotic immune proteins identified through homology to bacterial antiphage systems (*19*, *22*, *25*). For example, we identified a previously uncharacterised human protein, SIRal, homologous to the SIR2 family of antiphage systems (*25*). We demonstrated that SIRal plays a central role in the Toll-like receptor (TLR) pathway of mammalian innate immunity (*25*). This indicates that bacterial immunity can directly guide the discovery of novel immune components in eukaryotes, including within the human innate immune system.

Here, we asked whether ancestral immunity extends beyond the currently known examples and whether it can be used as a systematic framework for discovery. We reasoned that eukaryotic proteins carrying domains preferentially associated with bacterial antiphage systems would be enriched for immune functions. To test this, we developed the ancestral immune score, which quantifies the degree to which eukaryotic proteins are composed of domains associated with bacterial immune systems.

## High ancestral immune scores are associated with immune functions in eukaryotes

To systematically identify eukaryotic proteins associated with bacterial immunity, we developed an *ancestral immune score*. This metric quantifies the degree to which a eukaryotic protein is composed of protein domains specifically found in bacterial immune systems. In this framework, a high score indicates that a protein contains one or several domains that, in bacteria, are predominantly found in known or predicted immune proteins. In contrast, low-scoring proteins show weak domain-level association with bacterial immunity. To calculate this score, we developed a three-step computational pipeline. First, all protein domain families are scored by their association frequency with bacterial immunity. A higher score correlates with an increased probability to be immune. Second, eukaryotic proteins are annotated using the scored domains. Finally, as many eukaryotic proteins contain several domains, the scores of the different domains are combined into a single, protein-level ancestral immune score.

In the first step, protein domain families, as defined by profile Hidden Markov Models (HMM) from Pfam, DefenseFinder and custom profile HMM libraries, are assigned a *domain immune score* (denoted *d*) corresponding to the fraction of proteins in the family that are known, or predicted, to be involved in bacterial immunity (**Fig. 1A**, left, methods) (*17*, *24*, *26*). This heuristic exploits the fact that bacterial immune proteins can be identified by DefenseFinder or reliably predicted through their frequent genomic colocalization with known defense systems (**Fig. 1A**, left). The *domain immune score* therefore ranks protein domain families based on how specifically they capture bacterial immune proteins: only domain families that are mainly constituted of bacterial immune proteins exhibit a high domain immune score (which tends towards 1.0 when only bacterial immune proteins are captured, e.g. for TIR or CBASS Cyclase families) whereas protein families that are not involved in bacterial immunity, or comprising a mix of immune and non-immune proteins have lower scores (tending towards 0, e.g. for GTP_EFTU or LacI families) (**fig. S1, Table S1**). In the second step of the pipeline, eukaryotic proteins are annotated against the same HMM library to identify which eukaryotic proteins encode protein domains belonging to domain families scored in the first step (**Fig. 1A**, center). This assigns a domain immune score to each matched combination of protein domains. Finally, as many eukaryotic proteins encode several domains, an *ancestral immune score* (*a*) is computed reflecting the cumulative domain immune scores of its constituent domains into a single protein-level score (**Fig. 1A**, right, methods). Together, these three steps enable any eukaryotic protein to be scored by estimating the probability that its domains belong to families associated with bacterial immunity.

**Figure 1.**
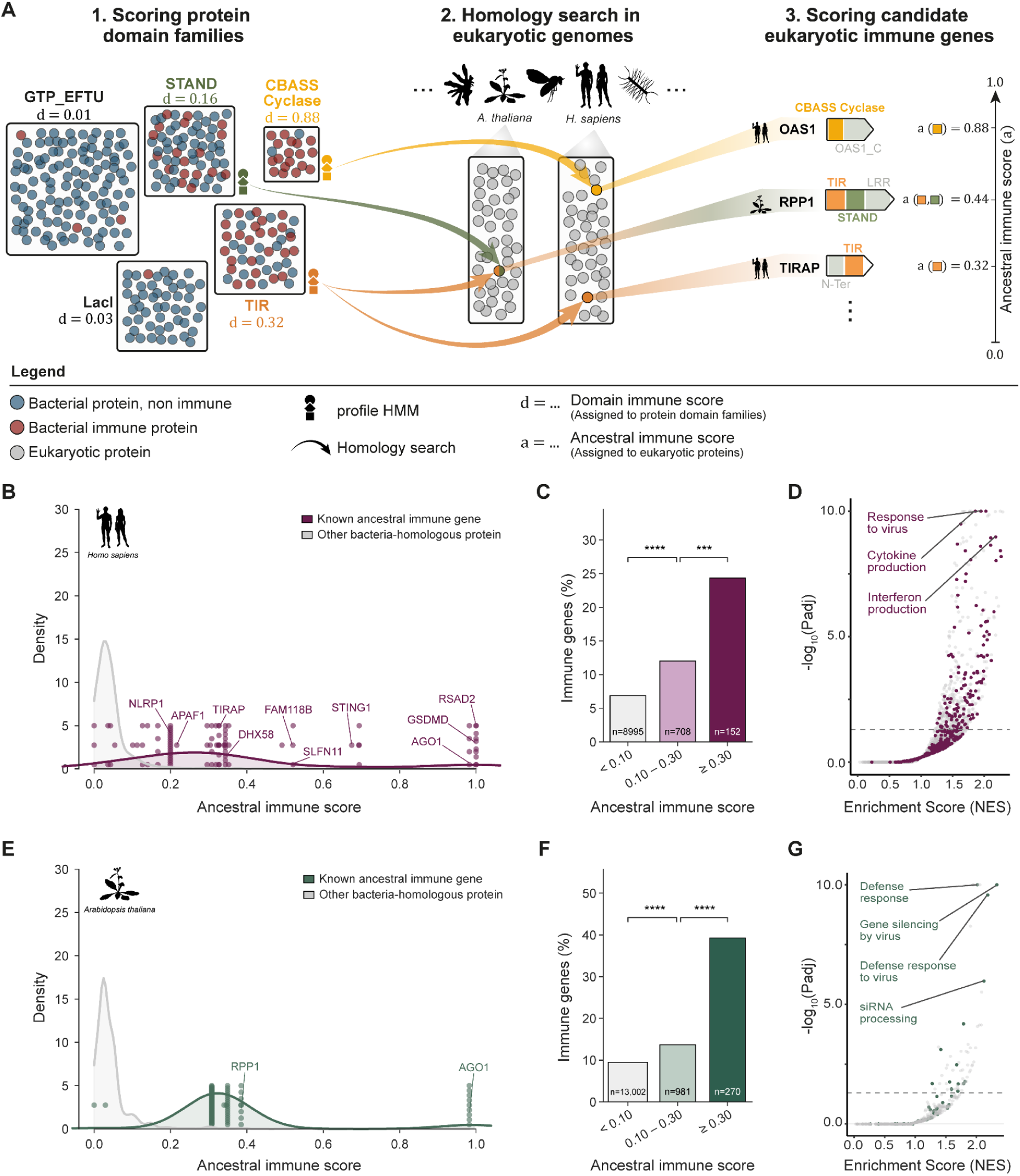
A systematic method to identify eukaryotic proteins carrying domains associated with bacterial immunity. **A.** Schematics of the pipeline to systematically detect close homologs of antiphage proteins in eukaryotes. The pipeline first assigns a domain immune score (*d*) to each protein family based on their ability to specifically capture known (DefenseFinder) and predicted (enrichment in defense islands) bacterial immune proteins. Five example protein domain families with their assigned score are shown: LacI, GTP_EFTU, CBASS Cyclase, STAND NTPase and TIR (left). The pipeline then annotates eukaryotic genomes using profile HMM modeling each protein domain family (center). Any eukaryotic protein is then assigned an *ancestral immune score* (*a*) by combining the scores of each individual domain as a joint probability (right, methods). **B.** Distribution of ancestral immune scores for positive control proteins (proteins involved in human innate immunity and already known to share homology with antiphage proteins, blue) compared with all other human proteins sharing homology with bacterial proteins (grey). **C.** Percentage of innate immune proteins found among human proteins sharing homology with bacterial proteins and with an ancestral immune score lower than 0.10 (grey), between 0.10 and 0.30 (light purple) or greater than 0.30 (dark purple). **D.** Gene Set Enrichment Analysis (GSEA) of human gene sets based on each gene’s ancestral immune score. Each data point represents a pre-defined set of human genes from GO:BP and the statistical enrichment (*29*). Coloured points (purple) correspond to immune (*e.g.* Defense response) or immune-adjacent (*e.g.* gene silencing by RNA) gene sets. **E.** Distribution of ancestral immune scores for positive control *A. thaliana* proteins (purple) compared with all other proteins from *A. thaliana* sharing homology with bacterial proteins (grey). **F.** Percentage of immune and resistance-associated proteins encoded by *A. thaliana* proteins sharing homology with bacterial proteins and with an ancestral immune score lower than 0.1 (grey), between 0.10 and 0.30 (light green) or greater than 0.30 (dark green). **G.** GSEA of *A. thaliana* gene sets from GO:BP based on each gene’s ancestral immune score (*29*). Coloured points (green) correspond to immune and immune-adjacent gene sets. Statistical analyses were performed using Fisher’s exact tests for panels C and F and preranked GSEA using fgsea for panels D and G (*30*, *31*). P-values were adjusted for multiple testing using the Benjamini-Hochberg procedure where applicable (*30*, *32*). *P < 0.05, **P < 0.01, ***P < 0.001, ****P < 0.0001.

We sought to evaluate the performance of our pipeline to specifically capture proteins with domains associated with bacterial immunity. We first reasoned that such a pipeline should retrieve already known examples of eukaryotic immune proteins sharing homology through at least one of their domains with antiphage proteins (hereafter referred to as “ancestral immune proteins”). To assess this, we focused on *Homo sapiens*, the eukaryotic model organism for which ancestral immune proteins are the best known. We established a list of all known ancestral immune proteins whose homology to bacterial antiphage immunity can be captured through profile HMM search, including Toll-like receptor proteins (TLR1 to 10), OAS1-3, STING, Viperin (RSAD2) and others, amounting to 100 proteins considered as positive controls, 96 of which having detectable homology to bacterial proteins using our profile HMM (**Table S2**). We compared the distribution of ancestral immune scores of positive controls with respect to all other human proteins sharing detectable homology with bacterial proteins. Ancestral immune scores of these positive-control proteins were significantly higher than those of background proteins (Mann-Whitney U test, n = 9,855; median 0.32 vs 0.03; P = 1.4 × 10⁻⁴⁹), and 88 of 96 positive controls falling in the top-scoring decile of all genes (9.1-fold enrichment, Fisher’s exact P = 2.3 × 10⁻⁷⁹) (**Fig. 1B**, **Table S2**). Certain well characterized innate immune proteins such as Viperin (RSAD2) or STING exhibit ancestral immune scores that tend towards 1 (1.0 and 0.67, respectively), indicating that most of their detected bacterial homologs are part of known or predicted bacterial immune systems (**Fig. 1B**). This shows that evolutionary connections between bacterial and human innate immunity are detectable using the ancestral immune score.

Beyond these positive controls, many human proteins received high ancestral immune scores despite not being previously linked to bacterial immunity. These included known immune proteins, such as ZNFX1 (0.86) and RIG-I (0.30), as well as less expected candidates, such as AQR (0.76) and ZGRF1 (0.49). We therefore asked whether high-scoring proteins were enriched for known immune functions. To test this, we assembled a curated list of human innate immune proteins (see methods) and compared their ancestral immune scores to those of non-immune human proteins. Functional annotation revealed that human innate immune proteins are markedly enriched among proteins with higher ancestral immune scores, compared with low scoring proteins (**Fig. 1C** and **Table S3**). This enrichment scaled with the score: among proteins sharing detectable homology with bacteria and bearing an ancestral immune score below 0.10 (n=8995), innate immune proteins accounted for only 6.5% —a fraction indistinguishable from the rate of innate immune proteins among human proteins bearing homology to bacteria overall (7.2%). This proportion rose to 12.0% among proteins having an ancestral immune score between 0.10 and 0.30, and to 24.3% among those scoring above 0.30. At the pathway level, Gene Set Enrichment Analysis (GSEA) of human genes ranked by ancestral immune score recovered canonical immune GO:BP terms among the strongest positive enrichments, including *defense response to virus* (NES = 2.02, P<0.001) and *type I interferon production* (NES = 2.09, P<0.001) (**Fig. 1D, fig. S2 and Table S4**). More broadly, immune and immune-adjacent GO:BP terms were over-represented among significant positively enriched pathways (odds ratio = 2.7, P = 6.2 × 10⁻¹⁶; **fig. S2**). Together, these results establish that human innate immune proteins have significantly higher ancestral immune scores than non-immune proteins.

Finally, we reasoned that our prediction pipeline should in principle be applicable to any eukaryotic organism, and explored the ability of our pipeline to retrieve close eukaryotic homologs of antiphage proteins beyond humans. We focused on *Arabidopsis thaliana*, a plant model organism for which ancestral immune proteins, such as RPP1 (TIR domain-containing NLR) and Argonaute-family proteins, have previously been reported in the literature (*27*, *28*) (**Table S2**). Similar to what we observed for humans, we found that the ancestral immune score discriminates known ancestral immune proteins from the rest of proteins having bacterial homologs in *A. thaliana* (Mann-Whitney U test; n = 14,253 proteins; median ancestral immune score 0.31 vs 0.03; P = 8.9 × 10⁻⁵⁸), with 93 of the 95 positive controls (98%) falling within the top-scoring decile (**Fig. 1E**, **Table S3**). Beyond these positive controls, we also observed that disease resistance-associated proteins were preferentially enriched among high scoring proteins compared with background proteins in *A. thaliana* (**Figs. 1F and 1G**).

Together, these analyses show that the ancestral immune score prioritizes immune-associated proteins across two different eukaryotic lineages, animals and plants. We thus reasoned that this score captures a predictive signal for immune function in eukaryotes. We leveraged this signal to identify candidate immune genes in humans and assess their potential contribution to innate immune responses.

## Human genes with high ancestral immune scores modulate interferon and inflammatory programs

To evaluate the ancestral immune score as a tool for immune gene discovery, we first focused on humans, where these pathways are best characterized. Viral exposure triggers innate immune responses marked by rapid transcriptional changes, including the induction of interferon-stimulated genes (ISGs). Thus, gene upregulation following viral exposure can serve as a proxy for immune involvement.

We tested whether genes induced after viral exposure were enriched for high ancestral immune scores, independently of prior functional annotation as immune genes. We analyzed publicly available single-cell RNA-sequencing data from peripheral blood mononuclear cells collected from 222 donors and exposed to SARS-CoV-2 or influenza A virus (IAV), considering transcriptional responses in myeloid cells, B cells, NK cells, CD4+ T cells, and CD8+ T cells (Fig. 2A) (*33*). Of the 11,789 genes expressed in these cells, 5,996 encoded at least one domain with detectable bacterial homologs and could therefore be assigned an ancestral immune score (**Table S5**). Across cell types, the proportion of virus-induced genes (log2FC ≥ 2, FDR < 0.05) increased with the ancestral immune score (**Fig. 2B** and **fig. S3**). Only 3.9% of expressed genes with scores <0.10 were induced upon viral stimulation, compared to 8.6% and 16.3% for scores 0.1-0.3 and >0.3, respectively. Genes with scores >0.3 were 4.8 times more likely to be induced than those <0.1 (Fisher’s exact test, odds ratio = 4.8, P = 1.2 × 10⁻⁷). Thus, high ancestral immune scores are associated with virus-induced expression, independently of prior immune annotation.

**Figure 2.**
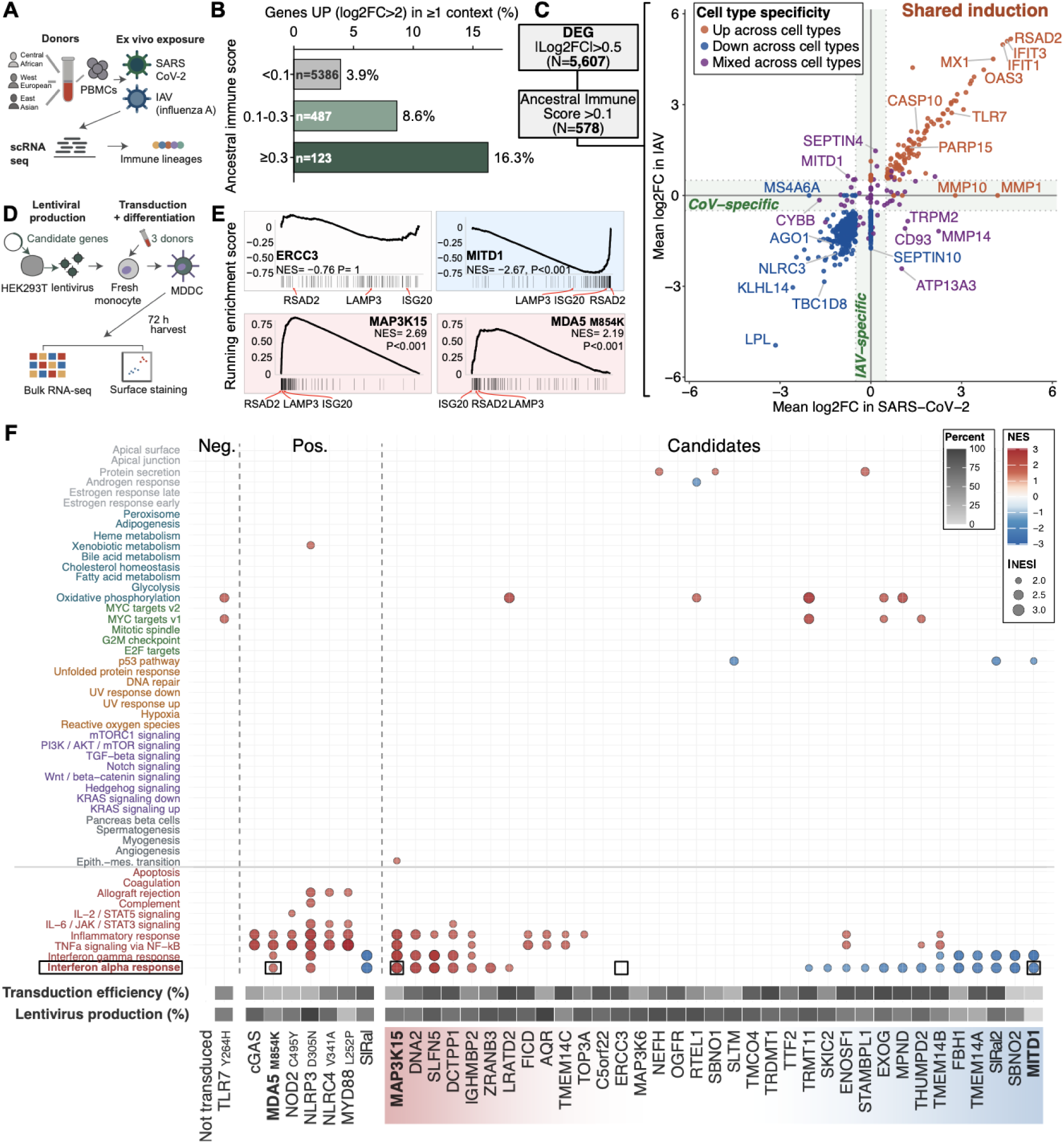
Human genes with high ancestral immune scores modulate interferon and inflammatory programs. **A.** Overview of the single-cell viral infection dataset used to test whether ancestral immune candidates are transcriptionally induced during infection (*33*). PBMCs from 222 donors of Central African, West European, and East Asian ancestry were exposed *in vitro* to SARS-CoV-2 or influenza A virus (IAV) and profiled by single-cell RNA-sequencing across 5 major immune lineages. **B.** Fraction of genes induced in at least one lineage-by-virus context as a function of ancestral immune score class (score classes 0–0.1, 0.1–0.3, 0.3–1). Induction was defined as FDR < 0.05 and log2 fold-change ≥ 2 in at least one of ten contexts. Bars show the percentage of induced genes; numbers inside bars indicate the number of genes tested in each class. Induction increased with ancestral immune score: genes scoring 0.1–0.3 (odds ratio = 2.3, P = 7.8 × 10⁻⁶) and 0.3–1 (odds ratio = 4.8, P = 2.7 × 10⁻⁷) were both enriched for induction relative to genes scoring 0–0.1 (one-sided Fisher exact test, Benjamini-Hochberg corrected). **C.** Mean transcriptional response of score-positive genes during SARS-CoV-2 and IAV infection. Each point represents one gene with ancestral immune score >0.1 and significant differential expression in at least one virus and cell lineage (n=578). Axes show the mean log2 fold-change across responsive lineages for each virus. Genes are colored according to their cell-type response pattern: consistently induced across cell types (red), consistently repressed across cell types (blue), or mixed across cell types (purple). Shaded regions highlight genes preferentially induced by SARS-CoV-2 or IAV, whereas the upper-right quadrant marks genes induced by both viruses. **D.** Design of the candidate overexpression screen in primary human monocyte-derived dendritic cells (MDDCs). Candidate genes and control constructs were cloned into lentiviral vectors and packaged in HEK293T cells; the resulting vectors were transduced into fresh monocytes from healthy donors, which were then differentiated into dendritic cells. Cells from three donors were collected 72 h after transduction and analyzed by bulk RNA-seq. **E.** Representative GSEA enrichment plots for the MSigDB Hallmark interferon-α response gene set (the same gene set highlighted in panel F), shown for four constructs (ERCC3, MITD1, MAP3K15 and MDA5) (*35*). For each construct, genes were ranked by DESeq2 log2 fold-change relative to the BFP control, and the running enrichment score was computed across the full ranked list (*38*). The curve rises at each interferon-α response gene and declines elsewhere; the maximum deviation from zero is the enrichment score. Vertical ticks mark the positions of interferon-α response genes in the ranked list, with three representative leading-edge genes (ISG20, RSAD2, LAMP3) labelled as examples. ERCC3 is a non-activating candidate, MITD1 shows interferon-repression, and MAP3K15 and MDA5(M854K) show interferon activation. **F.** MSigDB Hallmark pathway activity across overexpression conditions. Bubbles indicate MSigDB Hallmark pathways passing adjusted P < 0.001 and absolute normalized enrichment score (|NES|) ≥ 2 (*35*). Color indicates NES, with positive values (red) denoting pathway activation and negative values (blue) denoting pathway repression; bubble size indicates |NES|. The two greyscale rows below each construct indicate the transduction efficiency (top; BFP expression) and the lentivirus production in HEK293T cells (bottom; p24 concentration measured by ELISA), each relative to the BFP empty control. Negative controls and positive immune-activation controls are shown on the left, followed by candidate genes ordered by interferon and inflammatory response strength. Square outlines mark the MSigDB Hallmark IFN-α response enrichments shown as GSEA profiles in Fig. 2E.

Focusing on the 578 differentially expressed genes with an ancestral immune score >0.10, we compared their transcriptional responses to SARS-CoV-2 and IAV across immune cell types (**Fig. 2C, Table S6**). Most of these genes (452/578) responded to both viruses, while 126 were significantly differentially expressed in only one infection (115 IAV-only, 11 SARS-CoV-2-only). Among the 452 shared responders, 100 were induced by both viruses, with strongly correlated fold changes (Pearson r = 0.94) comprising 36 established ISGs including RSAD2 (Viperin), IFIT1, MX1, and OAS1, consistent with a canonical antiviral program (**Fig. 2C**, red). A further 300 genes were repressed, among them LPL and the ancestral immune regulators AGO1 and NLRC3 (**Fig. 2C**, blue), while the remaining 52 showed mixed, cell-type-dependent responses (**Fig. 2C**, purple). Together, these results show that the ancestral immune score identifies genes with coordinated, virus-responsive transcriptional profiles.

These analyses show an association between the ancestral immune score and virus-responsive expression, but do not establish a functional role for the identified genes in immunity. We therefore sought to functionally validate the prediction of immune genes based on the ancestral immune score by adapting an over-expression strategy previously used to systematically identify antiviral genes in humans (*34*). To identify immunomodulatory activity of candidate proteins, we overexpressed them in monocyte-derived dendritic cells (MDDC) from human blood, a cell type specialized in innate immune sensing and activation (**Fig. 2D**). In this system, overexpression of known ancestral immune proteins such as cGAS is sufficient to trigger immune responses, supporting its use for functional screening.

Protein expression was induced in MDDC via lentiviral transduction, and transcriptomes were analyzed after three days by bulk RNA-seq. Gene expression changes were quantified at the pathway level using GSEA across MSigDB Hallmark gene sets, relative to BFP-expressing controls (**Fig. 2D, Table S7, Table S8**) (*35*). Positive controls, including cGAS, and constitutively active variants of MDA5, NOD2, NLRP3, NLRC4, and MYD88, induced strong activation of innate immune pathways, with positive normalized enrichment scores (NES) for ‘inflammatory response’, ‘TNF signaling’, and ‘interferon’ (**Fig. 2E, F**). In contrast, SIRal overexpression led to negative NES for interferon pathways, suggesting a suppression of tonic inflammation in this context. These effects were largely specific to immune pathways, with minimal impact on non-immune processes (**Fig. 2E, F**). As expected, the negative control (TLR7 Y264H (*36*)) did not alter immune pathways in this system. This demonstrates that the experimental approach can identify immunomodulatory proteins capable of either activating or suppressing innate immune responses.

We then applied this approach to 35 candidate proteins with ancestral immune scores >0.1 and no well established immune function at the time of assay (**Fig. 2F**). 24 candidates out of 35 (69%) showed significant modulation of immune pathways, including interferon-α (n = 23), inflammatory response (n = 17), interferon-γ (n = 14), and TNF–NF-κB signaling (n = 14). MAP3K15, a protein of the mitogen activated kinase cascade displayed a strong activation of interferon responses (NES = 2.69 and 2.68 for IFN-α/γ). SLFN5, a Schlafen-family nucleic-acid-associated protein, elicited a similarly strong signature and strongly induced the nucleic acid sensor ZBP1 (log2FC = 6.7). DNA2, a nuclease-helicase, and DCTPP1, a dCTP pyrophosphatase, also activated type I interferon pathways (NES = 2.77 and 2.64). Conversely, MITD1, an ESCRT-associated protein (*37*), interfered with lentiviral production (**Fig. 2F, fig. S4, Table S9**) thereby reducing lentiviral particles exposure and transduction efficiency in MDDC, likely explaining the downregulation of interferon-response pathways (NES = −2.67 and −2.71; **Fig. 2E,F**). SBNO2, a putative transcriptional regulator, and FBH1, an F-box DNA helicase, strongly dampened tonic interferon-response programs. Overall, this screen identified 24 proteins with high ancestral defense score and immunomodulatory activity, suggesting that a substantial fraction may play *bona fide* roles in human immunity. We next selected representative candidates to test whether their immunomodulatory signatures reflected functional immune phenotypes.

## Functional and evolutionary characterization of three ancestral immune domains: MIT_C, TPR-S and patatin

### Identification of the antiviral factor MITD1 linked to the BREX antiphage system

Our analysis identifies MITD1 as a protein with a high ancestral immune score that interferes with lentiviral vector production (**Fig. 2F, fig. S4**, **fig. S5**). MITD1 is an ESCRT-associated protein comprising an N-terminal MIT domain and a C-terminal MIT_C domain (**Fig. 3A**) (*37*). The presence of the MIT_C domain (domain immune score *d*=0.91) in BrxL, a component of the bacterial BREX antiphage system, accounts for the elevated ancestral immune score of MITD1. Structural comparisons revealed strong similarity between the MIT_C domains of human MITD1 and bacterial BrxL (RMSD = 0.974 Å), supporting conservation of this fold (**Fig. 3B**). Phylogenetic analysis of the protein domain further positioned the MIT_C domain of MITD1 within a BrxL-related clade enriched in bacterial immune proteins (**Fig. 3A**). Eukaryotic MIT_C sequences formed a single MIT–MIT_C orthologous group nested within this bacterial clade, spanning diverse taxa including animals, choanoflagellates, and multiple protist lineages. These findings indicate that the MIT_C domain of MITD1 belongs to a conserved eukaryotic lineage derived from BrxL-like proteins.

**Figure 3.**
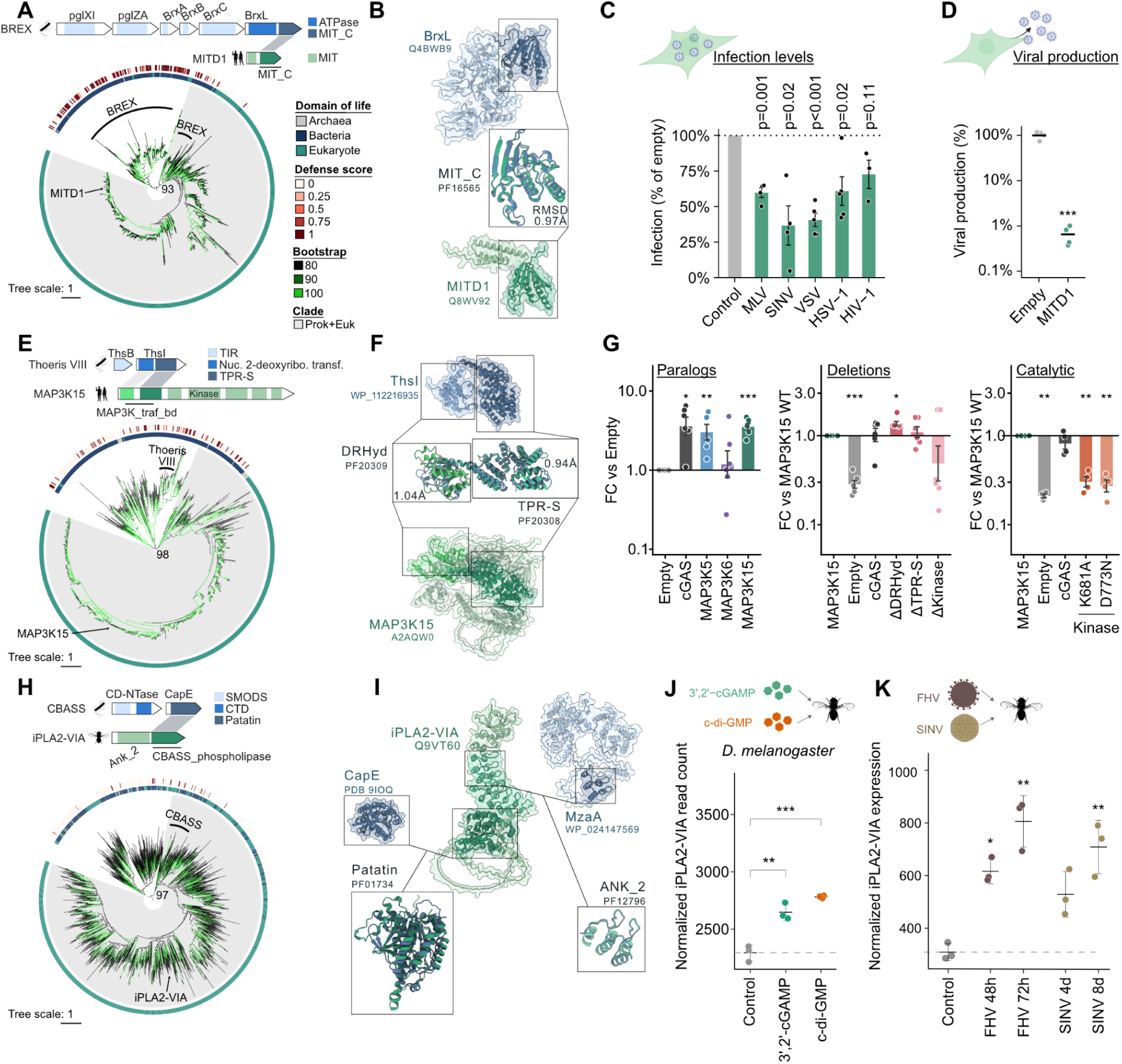
Functional and evolutionary characterization of three ancestral immune domains: TPR-S, MIT-C, Patatin. **A.** Genomic and domain organization of bacterial BrxL in the BREX antiphage system and of human MITD1, together with a maximum-likelihood phylogeny of MIT_C-domain proteins across the three domains of life. BrxL carries a C-terminal MIT_C domain (PF16565), whereas MITD1 carries the homologous MIT_C domain fused to an N-terminal MIT domain. Eukaryotic MIT–MIT_C proteins form a monophyletic lineage nested within the clade of BREX-associated BrxL proteins (grey shading). The tree was rooted on the longest branch separating eukaryotic and prokaryotic sequences. **B.** AlphaFold-predicted structures of human MITD1 (Q8WV92, green) and bacterial BrxL (Q4BWB9, blue). Superposition of the MIT_C domains shows high structural similarity (RMSD = 0.974 Å). **C.** Antiviral activity of human MITD1 against MLV, SINV, VSV, HSV-1 and HIV-1 GFP-encoding viruses. Infection levels are normalized to empty-vector control, set to 100%. Bars show mean; points show biological replicates; error bars indicate standard error of the mean. P-values are from a one-sample t-test of the empty-normalized infection against 100% (paired ratio test). **D.** HIV-1 production from cells expressing empty vector (control) or MITD1, measured by product-enhanced reverse transcriptase assay and expressed as percent of control (average set to 100%). Points show biological replicates. P-value is from a t-test on log10-transformed percent-of-control values. **E.** Genomic and domain organization of the bacterial Thoeris VIII antiphage system (*45*) and of human MAP3K15, together with a maximum-likelihood phylogeny of TPR-S-domain proteins across the three domains of life. Thoeris VIII encodes ThsI, which carries a Rossmann–TPR-S (R-TPRS) module comprising a Rossmann-fold domain of the N-deoxyribosyltransferase clan followed by a seven-repeat tetratricopeptide-repeat domain, four repeats of which match the TPR-S profile (PF20308), whereas MAP3K15 and its ASK-family paralogs carry the homologous R-TPRS module, comprising a Rossmann-fold deoxyribohydrolase domain (DRHyd) and TPR-S, together annotated in Pfam as MAP3K_TRAF_bd (PF13281) (*45*). Eukaryotic TPR-S proteins form a monophyletic lineage within a broader clade containing bacterial homologs enriched in antiphage-defense contexts (gray shading). The tree is midpoint-rooted. **F.** AlphaFold-predicted structures of human MAP3K15 (A2AQW0, green) and the bacterial Thoeris VIII protein ThsI (WP_112216935, blue). Insets show superpositions of the Rossmann-fold domains (MAP3K15 DRHyd, PF20309; RMSD = 1.037 Å) and of the TPR-S domains (PF20308; RMSD = 0.938 Å), which were aligned separately. **G.** CD86 surface expression (mean fluorescence intensity, gated on BFP⁺ transduced cells) across overexpression conditions, expressed as fold-change relative to a reference. Bars show the geometric mean; points show biological replicates (N ≥ 4); the solid black line marks the reference (fold-change = 1: Empty for Paralogs, MAP3K15 WT for Deletions and Catalytic mutants). Significance is from paired t-tests versus the reference (*P<0.05, **P<0.01, ***P<0.001); cGAS is included throughout as a positive control. Paralogs: relative to Empty, MAP3K15 and MAP3K5 significantly increase CD86, whereas the closely related MAP3K6 does not. Deletions: relative to MAP3K15 WT, constructs lacking DRHyd, but not lacking TPR-S, show increased CD86 expression. Catalytic mutants: relative to MAP3K15 WT, the kinase-dead mutants K681A and D773N abolish CD86 induction, indicating that kinase activity is required. **H.** Genomic and domain organization of the bacterial CBASS antiphage system and of *Drosophila melanogaster* iPLA2-VIA, together with a maximum-likelihood phylogeny of patatin-domain proteins across the three domains of life. CBASS encodes CapE, a patatin-family phospholipase effector, whereas iPLA2-VIA carries the homologous patatin domain (PF01734) fused to N-terminal ankyrin repeats (ANK_2, PF12796). Eukaryotic patatin proteins, including iPLA2-VIA, form a monophyletic lineage nested within a clade of CBASS-associated bacterial patatin proteins enriched in high defense scores (gray shading). The tree was midpoint-rooted. **I.** AlphaFold-predicted structure of *Drosophila melanogaster* iPLA2-VIA (AQ9VT60, green) compared with the bacterial CBASS effector CapE (PDB 9IOQ, blue), MzaA (WP_024147569.1, blue). Insets show superpositions of the patatin domains (PF01734; iPLA2-VIA versus CapE; RMSD = 1.012 Å) and of the ankyrin-repeat ANK_2 domains (PF12796; iPLA2-VIA versus MzaA; RMSD = 0.595 Å). **J.** Top: experimental design (data from Cai et al. (*49*)). Adult *D. melanogaster* and *D. serrata* (**fig. S8**) were injected with the cyclic dinucleotides 3’2’-cGAMP or 2’3’-c-di-GMP, or with Tris buffer as a control, and transcriptomes were profiled by RNA-sequencing seven days after injection. Bottom: iPLA2-VIA normalized read counts in *D. melanogaster* for each condition, reanalyzed here. Points show biological replicates; bars show the mean; error bars indicate SD. P-values are indicated (Wald test, Benjamini-Hochberg correction). **K.** iPLA2-VIA normalized expression across a viral infection time course in *D. melanogaster*, reanalyzed from previous studies (*50*, *51*). Points show biological replicates (n = 3); bars show the mean; error bars indicate SD. The dashed line marks the Tris-48 h mean. iPLA2-VIA is significantly induced by both FHV (2.0-fold at 48 h, adjusted P-value = 0.02; 2.6-fold at 72 h, adjusted P-value = 1.1 × 10⁻³) and SINV (1.7-fold at 4 d, adjusted P-value = 0.06; 2.3-fold at 8 d, adjusted P-value = 9.0 × 10⁻³), peaking at the later timepoint for both viruses. In the phylogenetic trees of panels A, E and H, inner track indicates the domain of life in which each protein is found and, for bacterial representative sequence, the outer track indicates the fraction of its homologs that are found encoded near known antiphage systems in bacterial genomes (defense score). Branch coloring indicates UltraFast Bootstrap support value.

Recent works identified MITD1 as an interferon-induced antiviral factor restricting flavivirus replication in microglia (*39*). We posit that it may have broader antiviral functions. We therefore assessed MITD1’s effect on infection by unrelated viral families. We challenged cells transiently transfected to express MITD1 with murine leukemia virus (MLV; retrovirus), Sindbis virus (SINV; positive single-stranded RNA virus), vesicular stomatitis virus (VSV; negative single-stranded RNA virus), herpes simplex virus 1 (HSV-1; DNA virus) or human immunodeficiency virus 1 (HIV-1; retrovirus) expressing a fluorescent reporter, and we quantified the percentage of infected cells expressing MITD1 by flow cytometry. Cells expressing empty vector were also infected with the reporter virus panel and used as negative controls. MITD1 expression reduced infection by 40–60% for MLV, SINV, VSV, and HSV-1 compared to the control (**Fig. 3C, fig. S6**). Given the role of MITD1 in ESCRT-mediated membrane remodeling (*37*, *40*) and defect in lentiviral particle production (**Fig. 2F**, **fig. S4**), we further examined HIV-1 particle release, which depends on ESCRT (*41*, *42*). Human MITD1 expression led to a ∼100-fold reduction in HIV-1 particle production, as measured via product-enhanced reverse transcriptase assay, and did not affect cell viability (**Fig. 3D**, **fig. S6**), suggesting an effect on late stages of the viral replication cycle, including virion assembly or release. Testing other MITD1 orthologs from Coquerel’s sifaka lemur and greater horseshoe bat in the same experimental set-up (human cells and viruses), confirmed its broad antiviral immune effect (**fig. S6**). These data show that MITD1 has an antiviral activity against multiple, unrelated viral families. Together, these results establish MITD1 as a broad antiviral factor, evolutionarily linked to BrxL proteins of the bacterial BREX system through its MIT_C domain, identifying it as a previously unrecognized ancestral immune domain.

### Apoptosis signal-regulating kinases (ASK) harbor an ancient bacterial immune domain

Among the experimentally tested candidates, MAP3K15 emerged as the strongest activator of innate immune pathways, including a strong induction of the interferon response (**Fig. 2F, fig. S7**). MAP3K15 belongs to the apoptosis signal-regulating kinase (ASK) family of MAP3Ks, alongside MAP3K5 and MAP3K6. ASK proteins are stress-activated kinases acting upstream of the p38 and JNK pathways (*43*). Previous studies described the N-terminal architecture of ASK proteins comprising a Rossman-fold domain (DRHyd) followed by a seven-repeat tetratricopeptide sensor domain (TPR-S), and proposed that this domain was acquired from bacteria (*44*).

Consistent with this previous prediction, ASK proteins contain a conserved N-terminal DRHyd–TPR-S architecture, hereafter termed the R-TPRS module, which overlaps the region detected by the MAP3K_traf_bd (PF13281) Pfam profile (**Fig. 3E**). The TPR-S and MAP3K_traf_bd profiles received domain immune scores of *d*=0.16 and *d*=0.20, respectively. We identified a similar domain combination in ThsI proteins from the bacterial antiphage system Thoeris VIII (*45*). Structural comparisons further supported this homology: the TPR-S and Rossmann-fold domains of MAP3K15 closely matched the corresponding domains of ThsI, with RMSDs of 0.938 Å and 1.037 Å, respectively (**Fig. 3F**). Phylogenetic analysis placed eukaryotic ASK proteins as a monophyletic group within a broader clade of bacterial proteins enriched in defense functions, including Thoeris VIII ThsI proteins (**Fig. 3E**). Together, these results indicate that the ASK family harbors a bacterial-derived R-TPRS module associated with bacterial immunity.

We next dissected the domains underlying the pro-inflammatory activity of MAP3K15. Overexpression of MAP3K15 in MDDC activates innate immune programs, including upregulation of the maturation marker CD86 (**Fig. 3G, Table S10**). Given that MAP3K15 is a kinase, we tested whether this activity depends on its catalytic function by generating a kinase-dead mutant carrying alanine substitutions at key catalytic residues. This mutant failed to induce CD86 expression, demonstrating that MAP3K15-driven inflammation requires kinase activity (**Fig. 3G**). We then assessed whether this property is shared across the ASK family. While MAP3K5 expression similarly induced CD86, MAP3K6 did not, indicating functional divergence (**Fig. 3G**). To identify the relationship between the ancestral R-TPRS module and the kinase activity, we generated truncated MAP3K15 constructs lacking individual domains. Deletion of the kinase or helical domains abolished CD86 induction, whereas removal of the DRHyd domain enhanced CD86 expression (**Fig. 3G**). Thus, the ancestral R-TPRS module appears to participate in the control of immune activation by the kinase domain of MAP3K15. Together, these findings place the ASK family within the ancestral immune repertoire through their conserved N-terminal R-TPRS module.

### An immunoresponsive Drosophila patatin identified through association with antiphage CBASS

We showed that the ancestral immune score can be leveraged to identify promising candidate immune genes in humans and next assessed whether this holds true beyond vertebrates. Patatin-like phospholipases A2 are widespread effectors of the CBASS antiphage system. Upon phage infection, CBASS enzymes produce cyclic dinucleotides, which activates the CapE/CapV patatin-domain effector, triggering phospholipid hydrolysis and restricting phage replication (*10*). This antiphage function is reflected in the high domain immune score of the patatin domain, leading some eukaryotic patatin-containing proteins to display elevated ancestral immune scores.

To investigate their evolutionary conservation, we reconstructed a phylogeny of patatin-domain proteins across all domains of life. This analysis identified a clade of bacterial patatin effectors associated with CBASS and enriched (*d=*0.24) in defense islands (CBASS patatin clade; **Fig. 3H**). This clade also includes a distinct eukaryotic lineage containing Drosophila iPLA2-VIA suggesting that this protein derives from antiphage patatins. Structural predictions support this relationship: the patatin domain of iPLA2-VIA closely aligns with the CapE structure (RMSD = 1.012 Å; **Fig. 3I**). Eukaryotic members of this clade also harbor N-terminal ankyrin-repeats detected by the ANK_2 Pfam, which is also slightly enriched (*d*=0.05) in bacterial defense systems like Mza (**Fig. 3I**). Together, these observations indicate that iPLA2-VIA combines two domains associated with phage defense, hinting at a potential role in immunity in Drosophila under our ancestral immunity hypothesis.

The cGAS-like receptors (cGLRs) form a widespread family of ancestral immune proteins across animals, including insects (*46*). In *Drosophila*, cGLRs sense dsRNA and produce cyclic dinucleotides such as 3′2′-cGAMP and 2′3′-c-di-GMP, which activate STING and trigger transcriptional induction of antiviral effectors (*47–49*). This immune activation can be recapitulated experimentally by injecting adult *D. melanogaster* with these cyclic dinucleotides, leading to robust antiviral transcriptional responses (*49*). In *D. serrata*, injection of 2′3′-c-di-GMP, but not 3′2′-cGAMP, similarly induces antiviral gene expression (*49*). To assess whether iPLA2-VIA participates in this pathway, we examined its transcriptional response to cyclic dinucleotide stimulation by reanalyzing data from (*49*). In *D. melanogaster*, iPLA2-VIA was significantly but modestly upregulated by both 3′2′-cGAMP (1.15-fold, Padj=0.004) and 2′3′-c-di-GMP (1.21-fold, Padj<0.001); in *D. serrata*, it was induced specifically by 2′3′-c-di-GMP (1.53-fold, Padj=0.02) and not by 3′2′-cGAMP (Padj= 1), as expected given that *D. serrata* is not responsive to 3′2′-cGAMP (**Fig. 3J, fig. S8, Table S11**). In an independent microarray reanalysis (*50*, *51*), iPLA2-VIA was induced up to 2.6-fold upon Flock House virus infection and up to 2.3-fold upon Sindbis virus infection in *D. melanogaster* (Padj ≤ 0.009, limma; **Fig. 3K, fig. S8, Table S12**). Thus, the inducible expression of iPLA2-VIA in response to Sting agonists and viral infection supports a potential role for this protein in Drosophila immunity. Together, these results identify patatin-like phospholipases as ancestral immune domains linking bacterial CBASS phospholipase effectors to a eukaryotic lineage. Although our data do not establish a direct antiviral function for iPLA2-VIA, they show that this conserved eukaryotic phospholipase is embedded in antiviral signaling, placing patatin phospholipases within the ancestral immune repertoire.

## Ancestral immune domains constitute a reservoir of candidate immune genes across eukaryotes

We showed that eukaryotic proteins harbouring domains that are closely homologous to domains found in antiphage defense are enriched for immune functions. To translate this observation into an operative resource, we developed *AncestralImmuneFinder*, a program designed to detect eukaryotic homologs of antiphage proteins. Similar to DefenseFinder for bacterial antiphage systems (*52*), AncestralImmuneFinder relies on a curated set of profile HMMs–here, modelling ancestral immune domains–to identify protein families of interest. The current version includes fourteen families—Agos; cGAS-like receptors (cGLRs); Death (including CARD domains); Gasdermin; MIT_C; NLR; Patatin; PNP; Schlafen/AlbA2; SIRim; STING; TIR; TPR-S; and Viperin — each with documented roles in both prokaryotic antiphage defense and eukaryotic immunity (**Fig. 4A**). For NLR detection, the program requires the presence of both a STAND NTPase domain together with C-terminal repeats. Once ancestral immune domains are detected, AncestralImmuneFinder estimates the ancestral immune score of each target eukaryotic protein based on the combination of ancestral immune domains the protein carries, and the respective domain immune score of each domain (**Fig. 4A**). This resource enables systematic annotation of eukaryotic proteins carrying ancestral immune domains and provides a foundation to explore the spread of ancestral immune domains across the tree of life.

**Figure 4.**
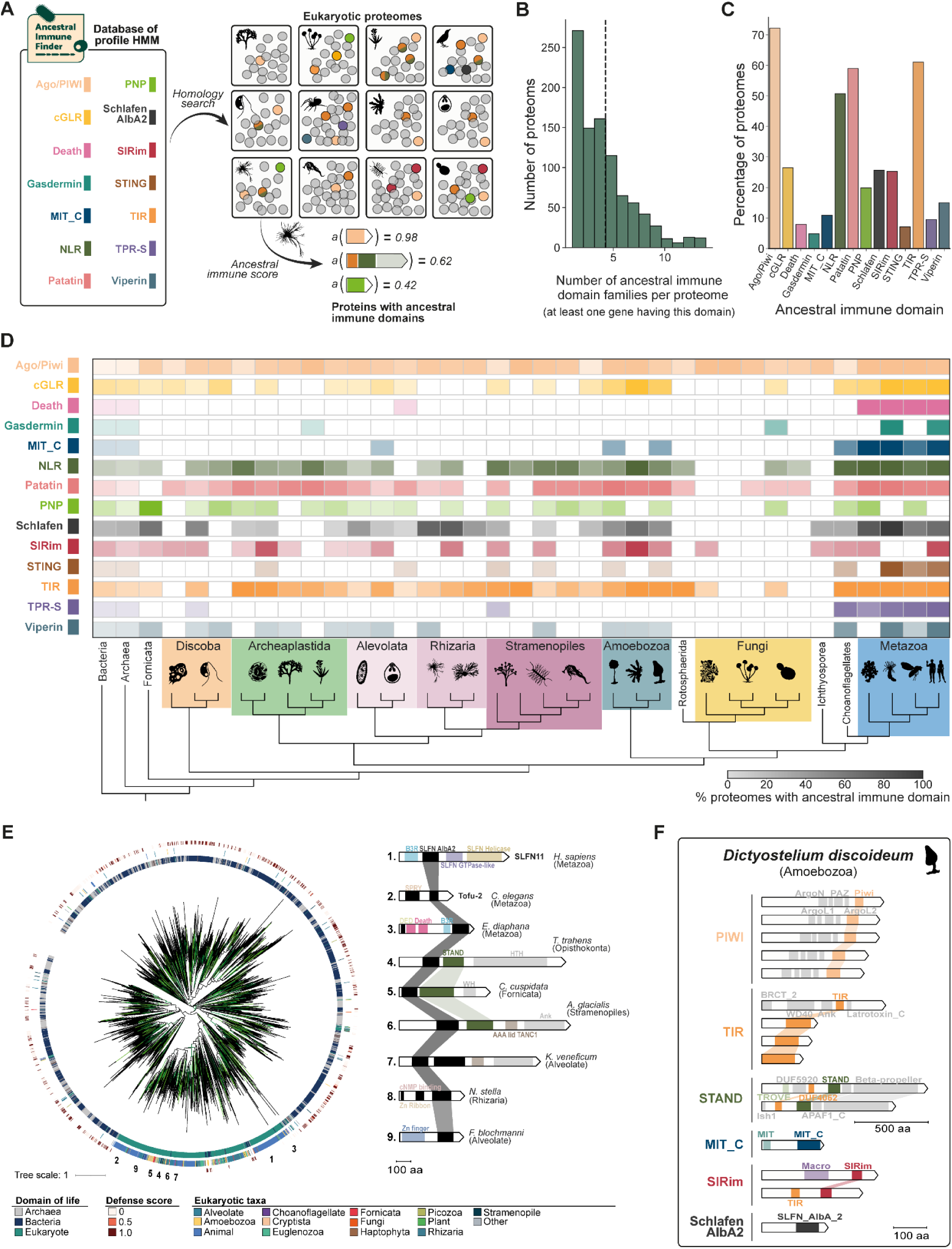
Ancestral immune domains are widespread in eukaryotes. **A.** Schematic describing the functioning of AncestralImmuneFinder, a tool to detect eukaryotic proteins harbouring homologs of protein domains involved in antiphage defense. AncestralImmuneFinder contains a curated set of profile HMM modeling protein domains commonly found in bacterial immunity and also found in experimentally validated eukaryotic immune proteins. A total of 14 protein domain families are modeled in the software. The program also contains the domain defense score of each of the modeled domain families, and allows to estimate the ancestral immune score of any target eukaryotic protein of interest based on its combination of ancestral immune domains. B. Distribution of the number of distinct ancestral immune domain families encoded per eukaryotic proteome in the EukProt database (*53*). An ancestral immune domain family is detected in a eukaryotic proteome when at least one gene harboring a domain from this family is detected by AncestralImmuneFinder. Vertical dashed line indicates the average number of ancestral immune domain families with eukaryotic proteomes. C. Distribution of each ancestral immune domain family among eukaryotic proteomes. For each eukaryotic proteome, presence of an ancestral immune domain family is only reported if the domain is detected in at least three distinct proteomes. D. Taxonomic distribution of the ancestral immune domain families modeled in AncestralImmuneFinder. Each cell in the table represents the percentage of eukaryotic genomes from a given taxonomic group that encode at least one gene harbouring a given ancestral immune domain. The presence of an ancestral immune domain is only reported in a eukaryotic taxon if it is found in at least three different genomes belonging to this taxon. E. Phylogenetic tree of the Schlafen/AlbA2 protein domain family (left) and protein domain architecture of selected eukaryotic homologs from this family (right). The tree is midpoint rooted. Tree annotations correspond to the domain of life of origin of each protein (inner ring), eukaryotic taxon for eukaryotic proteins (central ring) and defense score for bacterial proteins (outer ring). Branch colouring corresponds to UltraFast Bootstrap support values. F. Repertoire of ancestral immune genes detected by AncestralImmuneFinder encoded in *Dictyostelium discoideum* AX4.

We next used AncestralImmuneFinder to characterize ancestral immune repertoires across eukaryotic proteomes from the EukProt database (993 eukaryotic proteomes) (*53*). Ancestral immune content varied widely across genomes, both in the diversity of domain families detected and in the number of genes carrying them. Genomes encoded between zero and all 14 modeled ancestral immune domain families, with an average of 4.0 families per genome, and carried a median of 10 ancestral immune genes, although some encoded several hundred (**Fig. 4B; fig. S9A**). This heterogeneity was partly structured by taxonomy: metazoans encode the broadest repertoires of modeled domains whereas Streptophyta often carried large but less diverse repertoires dominated by TIR-domain NLRs and PIWI proteins (**fig. S9B, C**), and most protist lineages encode few or no detectable ancestral immune domains. This heterogeneity likely reflects an ascertainment bias because many ancestral immune domains were first characterized in animals. Within taxa, the number of ancestral immune genes per genome — irrespective of domain family — varies substantially between related species, suggesting frequent gene duplication and loss (**fig. S9C**). Likewise with bacterial defense systems, repertoire size and domain diversity were positively correlated, suggesting that some lineages expanded both the number and diversity of ancestral immune genes, while others mainly expanded specific domain families (linear mixed-effects model with taxon as a random intercept: β = 9.7, marginal r² = 0.29, p = 9.3 × 10⁻³⁹; **fig. S9D**) (*52*). Together, these analyses show that ancestral immune domains are widespread across eukaryotes and exhibit a patchy and uneven distribution.

We then shifted from genomes to individual domain families and asked how each ancestral immune domain is distributed across the eukaryotic tree (**Fig. 4C,D**). We recovered the broad eukaryotic distribution previously reported for Ago/PIWI and NLRs, detected in 72% and 51% of genomes (92% and 76% of eukaryotic taxa, respectively), whereas other domains were rarer, such as Gasdermins, detected mostly in fungi and animals and present in only 5% of the analyzed genomes (20% of eukaryotic taxa) (**Fig. 4C; fig. S9E**). Other domains, such as Viperins, showed a sparse distribution, being found across diverse eukaryotic taxa (41%) but in only 15% of genomes, consistent with previous reports (*54*) suggesting extensive lineage-specific retention and loss (**Fig. 4C, D**; **fig. S9C**). Domains also differed markedly in copy number per genome, indicating that some families are especially prone to expansion once established in a lineage, as illustrated by TIR domains in Chloroplastida, where individual genomes can encode dozens, up to nearly 200, of TIR domain-containing proteins (**fig. S9F**). Finer taxonomic analysis further revealed patchy distributions for most ancestral immune domains, suggesting recurrent gains, losses and lineage-specific expansions of these protein domain families (**Fig. 4D**). TIR enrichment, for example, extended beyond streptophytes to neighboring Archaeplastida and several SAR lineages (Stramenopiles-Alveolates-Rhizaria), including brown algae, whereas choanoflagellates, fungi and metazoans shared a comparatively rich repertoire of ancestral immune domains that distinguished them from other eukaryotes. Together, these patterns indicate that the eukaryotic repertoire of ancestral immune domains is highly dynamic and shaped by recurrent lineage-specific gains, expansions and losses.

Having mapped ancestral immune domains across eukaryotic taxa, we next examined the diversity of the genes that carry them. We focused on Schlafen/AlbA2 domains, first described in mammalian immunity (*55*), later shown to constitute a widespread family of prokaryotic antiphage nucleases, fused to a diverse array of phage-sensing domains (*21*). AncestralImmuneFinder detected Schlafen/AlbA2-domain proteins across most eukaryotic supergroups (**Fig. 4D**), including both known immune genes and uncharacterized candidates. In humans, it recovered all seven Schlafen paralogs (**Fig. 4E**), including SLFN11 (*56*), an interferon-stimulated restriction factor (*57*), and SLFN5, which we identify here as immunomodulatory (**Fig. 2F**). In *Caenorhabditis elegans*, it identified Tofu-2 (*58*), a known component of piRNA biogenesis required for mature 21U-RNA production and germline transposon silencing (**Fig. 4E**). Across more distant lineages, Schlafen domains appeared in architectures suggestive of an immune function, including fusions to Death domains in the pale anemone (*Exaiptasia diaphana)* and to NLR-like architectures combining STAND NTPase and leucine-rich repeat domains in eukaryotes across diverse lineages (**Fig. 4E**) (*17*, *21*, *59*, *60*). More broadly, Schlafen/AlbA2 domains were frequently associated with nucleotide- or nucleic acid-binding domains, suggesting potential roles in nucleic-acid recognition or targeting. AncestralImmuneFinder also uncovers Schlafen/AlbA2-containing proteins in organisms where immunity has not been studied yet such as basal eukaryotes from the Fornicata lineage (e.g. the free-living organism *C. membranifera*), which may help decipher the evolutionary history leading to the widespread distribution of Schlafen/AlbA2 domains in eukaryotes. Together, these examples show that AncestralImmuneFinder can be used to explore the diversity and architecture of ancestral immune domain-containing proteins across eukaryotes.

Because our knowledge of immune genes is strongly biased toward animals and plants, we next asked whether AncestralImmuneFinder could reveal potential candidate immune innovations in more distant eukaryotic lineages. We focused on the social amoeba *Dictyostelium discoideum* as a genetically tractable amoebozoan whose immune repertoire remains only partially characterized. In *D. discoideum*, AncestralImmuneFinder identified six families of ancestral immune genes: PIWI, TIR, STAND, MIT_C, Schlafen and SIRim (**Fig. 4F**). Several of these hits correspond to domains with established defensive roles in this organism. AgnA, a PIWI-family protein, silences the DIRS-1 retrotransposon (*61*), whereas TIR-domain proteins have been linked to antibacterial defense and NAD⁺-dependent cell death (*62*, *63*). The same analysis also highlighted candidates with no assigned immune function in *D. discoideum*, including STAND-containing NLR-like proteins, a MIT_C-domain protein related to human MITD1, a Schlafen-domain protein and two SIRim proteins, one fused to a divergent Macro-like domain and the other to a TIR domain. Together, these examples illustrate the potential of AncestralImmuneFinder to pinpoint candidate immune genes beyond traditional eukaryotic model organisms.

Overall, AncestralImmuneFinder enables systematic detection of eukaryotic genes carrying domains related to bacterial immunity, providing a resource to trace the evolutionary history of these protein domain families, as well as to unearth candidate immune genes across eukaryotes.

## Discussion

Here, we asked whether bacterial antiphage immunity could be used to identify immune genes in eukaryotes. We developed the ancestral immune score, a domain-based metric that quantifies the degree to which eukaryotic proteins are composed of domains associated with bacterial immune systems. This score identifies human candidates that modulate interferon and inflammatory programs. Together, these results show that bacterial immunity can guide the discovery of candidate eukaryotic immune genes without prior functional annotation. Extending this approach across eukaryotes with AncestralImmuneFinder suggests that ancestral immune domains are widespread in eukaryotic genomes, but unevenly distributed across lineages. This patchy distribution suggests that ancestral immunity constitutes a repertoire of domains that has been differentially retained, expanded and combined across eukaryotic lineages.

This strategy captures only one part of eukaryotic immunity. By construction, the ancestral immune score detects proteins carrying domains already associated with bacterial immunity. It will miss eukaryotic immune innovations with no detectable bacterial homology, as well as ancient shared domains that have diverged beyond recognition. Conversely, a high ancestral immune score does not by itself establish immune function. The candidates identified here should therefore be viewed as prioritized hypotheses for functional testing, and the reservoir detected by AncestralImmuneFinder as a discovery space rather than a definitive catalog of immune effectors.

A central implication of our work is that protein domains, rather than complete genes, provide a useful unit to trace immune conservation across deep evolutionary time. Immune-associated domains recur in varied architectures and across unrelated pathways, consistent with extensive recombination and reuse. Despite this architectural plasticity, some domains remain preferentially associated with immunity across distant organisms. Why this occurs remains an open question (*9*, *64*). Shared pathogen strategies may repeatedly select for similar biochemical activities, such as nucleic-acid recognition, NAD^+^ manipulation, membrane disruption or programmed cell death. Alternatively, immune systems may preferentially reuse domains that are sufficiently insulated from core cellular processes to limit deleterious cross-reactivity. In this view, ancestral immune domains could form an evolutionary reservoir from which new immune proteins can be recurrently assembled in different lineages.

## Material and methods

### Database of genomes

We downloaded 1572 eukaryotic genomes and 32,800 bacterial complete genomes from the RefSeq database in May 2023 (*65*). In addition, 5,869 archaeal genomes were also downloaded from the Genome Taxonomy Database (GTDB) in October 2025 and were aggregated with 496 inhouse Asgard archaeal genomes resulting in a database of 6,365 archaeal genomes (*54*, *66*). We also downloaded 993 eukaryotic proteomes from EukProt v3 (*53*). This resulted in a database comprising a total of 41,730 genomes spanning the three domains of life.

### Building a curated set of genes predicted to be involved in bacterial immunity

We first sought to identify all bacterial proteins predicted to be involved in bacterial immunity based on genomic evidence. We first annotated the full database of complete bacterial genomes from RefSeq using DefenseFinder (v2.0.2) to identify homologs of known bacterial immune protein families (*52*, *67*, *68*). We also assigned to each bacterial protein in the database a *defense score*, measuring the propensity of proteins from this family to be found in the vicinity of known antiphage systems in bacterial genomes. To do so, we used the following pipeline: we clustered all proteins using mmseqs2 (v17.b804f, easy-linclust –cov-mode 0) at 95% amino acid identity/90% coverage (“cluster@95”) to dereplicate proteins (*69*, *70*). We then identified all cluster@95 containing at least one homolog found in the vicinity (± 10 genes) of at least one antiphage system in bacterial genomes. The defense score of a protein was then defined as the fraction of cluster@95 that are found in the vicinity of at least one antiphage system over the total number of cluster@95 found in its cluster@50.

To further curate our predictions of proteins involved in antiphage defense, we excluded protein families matching criteria expected for non-immune activities, MGE-associated proteins, rather than bona fide antiphage systems. Proteins were deemed “forbidden” if they were shorter than 80 amino acids, belonged to the persistent genome (>99% of strains, as known antiphage systems are typically part of the flexible genome using PanACoTA, version 1.4.1), or showed homology to prophage genes (PHROG database, functional categories linked to phage structure/replication), Integrative and Conjugative Elements (ICE, using MacSyFinder v2 and ConjScan models), plasmid mobility/partitioning genes, transposable elements, fimbriae, or secretion system components (homology searches using HMMER v3.4 and Pfam profiles) (*68*, *71–75*). Any gene meeting one of these criteria was excluded from the raw immune gene set regardless of its defense score or predicted involvement in an antiphage system according to DefenseFinder. In the end, proteins predicted as involved in antiphage defense through DefenseFinder detection or defense score (defense score greater or equal to 0.15) and not belonging to the set of forbidden genes was included in the curated set of immune proteins.

### Assignment of domain immune scores to protein domain families

We then assigned a *domain immune score* (*d*) profile HMM of interest, which is an estimator of the probability for a protein to be defensive given a HMM of interest. All bacterial genomes in our database were first annotated using profile HMM from Pfam (v38), DefenseFinder (v2.0.2) and inhouse database of profile HMM (n=27,240 profiles in total) using HMMER (v3.4, cut-ga and minimum profile HMM coverage of 0.30) (*67*, *75–78*).

To assign a domain immune score to each profile HMM, we then focused on cluster@95 to remove protein redundancy (proteins clustered with mmseqs linclust, using the procedure described in the previous paragraph) (*70*). For each profile ℎ, let *n_h_* be its number of distinct bacterial cluster@95 hits and *n_immune_*_, ℎ_ the number of those hits belonging to the curated set of bacterial immune proteins. The profile HMM’s domain immune score *d* is the fraction of cluster@95 belonging to the curated set of immune proteins over the total number of bacterial cluster@95 proteins annotated by the profile:

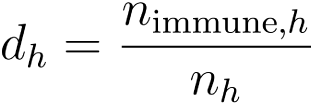

Statistical significance of the enrichment of bacterial immune proteins among a profile’s proteins, relative to the whole set of annotated bacterial proteins, was tested with a one-sided Fisher exact test (SciPy fisher_exact, alternative=“greater”, SciPy 1.18.0, (*31*)) on the 2×2 table

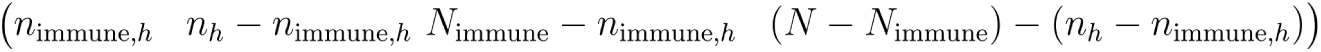

Where *N* = 26, 602, 968 is the total number of bacterial cluster@95 in our database and *N* = 1, 136, 394 is the total number of cluster@95 in the curated set of immune proteins. Raw p-values were corrected for multiple testing across all profiles by the Benjamini–Hochberg procedure (statsmodels multipletests, method=“fdr_bh”, statsmodels 0.14.6 (*32*)), giving the adjusted p-value. This process allowed assigning a domain immune score to each profile HMM in our dataset of profiles.

### Assignment of an ancestral immune scores to eukaryotic proteins

We then relied on each profile HMM’s domain immune score to assign an *ancestral immune score* to each eukaryotic protein from RefSeq eukaryotic genomes and EukProt v3 (*52*, *53*, *65*, *67*, *76–78*). Eukaryotic proteins were annotated using all profile HMM (v3.4, cut-ga and minimum profile HMM coverage of 0.30) (*78*). For each protein, profile HMM hits were dereplicated so that, at any given position, we only kept the best profile HMM hit (highest bit score) among all homologous profiles annotating the same position.

The ancestral immune score *a* of a eukaryotic protein *g* was then assigned by combining the domain immune score of every (dereplicated) profile HMM matching the protein. The ancestral immune score is defined as a soft OR gate computed from the domain immune score of each individual domain constituting the protein. Formally, for a protein *g*, let *HMM*(*g*) be the set of valid profiles matching it. The aggregation of each profile’s domain immune score ℎ is performed using the following formula (joint probability):

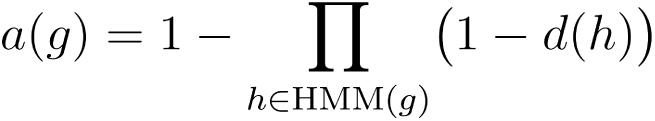

Before aggregation, a profile HMM was subjected to a single validity gate: it was retained only if it had at least 30 bacterial cluster@95 hits (*n_h_* ≥ 30). Profiles below this threshold were not taken into account for the computation of protein ancestral immune scores, as their assigned domain immune score was considered unreliable because of their low number of hits.

This process enabled us to assign an ancestral immune score to each eukaryotic protein in our database.

### Curation of lists of genes known to be involved in immunity in *H. sapiens* and *A. thaliana*

For *H. sapiens*, immunity-associated genes were compiled from three independent resources over the 20,598 protein-coding genes in org.Hs.eg.db (v3.16.0), using HGNC symbols as the common identifier. (i) From the Gene Ontology (GO.db v3.16.0; AnnotationDbi v1.60.2), all genes annotated to any of four terms: immune system process (GO:0002376), immune response (GO:0006955), innate immune response (GO:0045087), or adaptive immune response (GO:0002250) (n = 2,556). (ii) From Reactome (MSigDB C2:CP:REACTOME collection, msigdbr v26.1.0), genes in the three top-level mechanistic immune branches: Innate Immune System, Adaptive Immune System, and Cytokine Signaling in Immune system (n = 2,175) (*79*). (iii) From InnateDB, manually curated gene records restricted to *Homo sapiens* (NCBI taxonomy ID 9606) and matched to current HGNC symbols (n = 935). Each resource contributed one vote per gene, and a gene was designated immune when supported by at least two of the three resources (n = 1,330 of 20,598) (*80*).

For *A. thaliana*, immunity-associated genes were compiled over the 27,416 protein-coding genes in org.At.tair.db (v3.16.0; TAIR locus identifiers): all genes annotated to the GO biological-process term defense response (GO:0006952) were retained (n = 2,588 of 27,416) (*29*).

### Reanalysis of viral-infection single-cell RNA-seq data

To test whether genes with high ancestral immune scores are transcriptionally regulated during viral infection, we reanalyzed a published single-cell RNA-seq dataset of peripheral blood mononuclear cells from 222 donors exposed ex vivo to SARS-CoV-2, influenza A virus (IAV) or mock control (33). Differential-expression results were analyzed across five major immune lineages: B cells, myeloid cells, NK cells, CD4+ T cells and CD8+ T cells. Viral-response tables were intersected with the human ancestral immune score table, giving a tested universe of 5,996 genes with a valid test in all ten lineage-by-virus contexts. Genes were grouped into three mutually exclusive ancestral immune score classes: <0.1, [0.1, 0.3) and ≥0.3. For the gene-level induction analysis, a gene was considered induced if it showed FDR < 0.05 and log2 fold-change ≥ 2 in at least one lineage-by-virus context. The fraction of induced genes was computed in each score class, and enrichment of each higher class relative to the **<0.1** reference class was tested with one-sided Fisher’s exact tests (Benjamini-Hochberg-corrected across classes). For analyses including repression, differentially expressed genes were defined with the same FDR threshold and an absolute log2 fold-change ≥ 2. For the SARS-CoV-2 versus IAV response comparison, genes with score > 0.1 were retained when significantly differentially expressed in at least one virus (FDR < 0.05, absolute log2 fold-change ≥ 0.5). For each gene and virus, the plotted value is the mean log2 fold-change across significant lineages; genes with no significant lineage for a given virus were assigned zero for that axis. Genes were classified as induced, repressed or mixed according to the direction of their significant changes across cell types.

### Immune gene annotations and enrichment analyses

Immune gene annotations were assembled independently for human and Arabidopsis. Human immune genes were defined from three curated resources: Gene Ontology immune terms (GO:0006955, GO:0002376, GO:0045087 and GO:0002250), Reactome immune pathways from MSigDB C2:CP:REACTOME, and human InnateDB genes (*79*, *80*). Gene Ontology annotations were considered as one source, irrespective of the number of immune-related GO terms associated with a gene. Genes annotated as immune in at least two of these three resources were retained as high-confidence immune genes; the full annotation table is provided in **Table S3**. Arabidopsis immune and disease-resistance genes were defined from Gene Ontology biological process terms related to defense response, antiviral defense, innate immunity, oomycete defense and salicylic acid signaling (GO:0006952, GO:0051607, GO:0045087, GO:0002229 and GO:0009863).

Immune enrichment was tested among genes assigned an ancestral immune score. For Arabidopsis, genes were additionally restricted to those with more than 30 bacterial homologs, and duplicate entries were collapsed by retaining the highest ancestral immune score per gene. Genes were grouped using the same score thresholds in both species: score <= 0.1, score > 0.1 and score > 0.3. The proportion of immune genes in each group was compared with the remaining scored-gene background using Fisher’s exact test, with Benjamini-Hochberg correction when multiple groups were tested.

Gene set enrichment analyses were performed by ranking genes from highest to lowest ancestral immune score. Genes with score equal to zero were excluded from ranked analyses, and ties were resolved using the adjusted P-value of the associated Fisher enrichment test. Human analyses used MSigDB Hallmark, Reactome and Gene Ontology Biological Process gene sets; Arabidopsis analyses used Gene Ontology Biological Process gene sets. Preranked GSEA was performed in R using fgsea v1.38.0, with gene sets restricted to 20-500 genes and P-values adjusted for multiple testing by the Benjamini-Hochberg correction (*30*). Gene sets were classified as immune, immune-adjacent or other for visualization.

Analyses used R v4.6.0 with AnnotationDbi v1.74.0, org.Hs.eg.db v3.23.1, org.At.tair.db v3.22.0, msigdbr v26.1.0 and fgsea v1.38.0 (*30*, *35*, *81*).

### Candidate overexpression screen in human monocyte-derived dendritic cells

#### Human subjects

Peripheral blood mononuclear cells (PBMCs) were isolated from buffy coats obtained from anonymous healthy blood donors under approval from the Institut National de la Santé et de la Recherche Médicale ethics committee. Donor metadata collected between 2019 and 2023 included 42% female and 58% male donors, with a mean age of approximately 41 years.

#### Cell lines and cell culture

293FT cells were used for lentiviral vector and virus-like particle production. Cell line identity was validated by STR profiling using POWERPLEX 16HS analysis. 293FT cells were cultured in DMEM supplemented with 10% fetal bovine serum (FBS; Thermo Fisher Scientific; Cat# 15377636) and penicillin-streptomycin, and were confirmed to be mycoplasma-free.

Human PBMCs were isolated from buffy coats by Ficoll-Paque PLUS density-gradient (Dutscher; Cat# 17-1440-03) centrifugation. CD14+ monocytes were purified from PBMCs by positive selection using anti-human CD14 magnetic beads (Milteny Biotec , Cat# 130-050-201). To generate monocyte-derived dendritic cells, CD14+ cells were cultured in RPMI supplemented with 10% FBS, penicillin-streptomycin, gentamicin at 50 µg/ml and HEPES, in the presence of recombinant human GM-CSF (Miltenyi Biotec; Cat# 130-093-867) and IL-4 (Miltenyi Biotec; Cat# 130-093-922).

#### Constructs

Candidate and control open reading frames were cloned into the pTRIP-SFFV-tagBFP-2A lentiviral expression vector. Where indicated, coding sequences were codon-optimized, synthesized by Genscript, and inserted into pTRIP-SFFV-tagBFP-2A. All plasmids used in this study are listed in the Key Resources Table. Plasmid DNA was purified using the low-endotoxin HiPure plasmid kit.

The screen included 35 candidate genes selected among high ancestral immune score genes without established immune or antiviral function, together with negative and positive controls. BFP-only and non-transduced cells were used as negative controls. Positive controls included cGAS and hyperactive variants of innate immune sensors, including MDA5(M854K), NOD2(C495Y), NLRP3(D305N), NLRC4(V341A) and MYD88(L252P). TLR7(Y264H) was included as a lupus-associated gain-of-function variant that did not auto-activate in this experimental setting and was therefore treated as an additional negative control.

#### Lentiviral vector and Vpx-containing VLP production

Viral particles were produced by transfection of 293FT cells in 6-well plates using 3 µg total plasmid DNA and 8 µl TransIT-293 reagent (Euromedex; Cat# MIR2706) per well. For VSV-G-pseudotyped SIVmac VLPs, cells were transfected with 0.4 µg CMV-VSV-G and 2.6 µg pSIV3+. For pTRIP-SFFV lentiviral vectors, cells were transfected with 0.4 µg CMV-VSV-G, 1 µg psPAX2 and 1.6 µg pTRIP-SFFV-BFP-2A expression vector.

One day after transfection, medium was removed, cells were washed once, and fresh medium was added. Viral supernatants were harvested one day later, filtered through 0.45 µm filters and used fresh. Viral titers were measured by HIV-1 p24 ELISA (Xpressbio; Cat# XB-1010). ELISA absorbance was acquired on a CLARIOstar plate reader and analyzed using MARS Data Analysis Software.

#### Monocyte transduction and differentiation

Purified CD14+ monocytes were counted and resuspended at 1 × 10⁶ cells/ml in medium containing 3 µg/ml protamine (SIGMA;Cat# P4020-1G; CAS: 53597-25-4). GM-CSF and IL-4 were added at 30 ng/ml and 150 ng/ml, respectively, and 3 ml of cell suspension, corresponding to 3 × 10⁶ cells, was plated per well in 6-well plates. For transduction, 3 ml of medium or Vpx-containing SIVmac VLPs was added first, followed by 3 ml of filtered pTRIP-SFFV-BFP-2A lentiviral supernatant encoding candidate or control open reading frames.

Three days after transduction, approximately 0.2 × 10⁶ cells were collected for flow-cytometry analysis. Cell-surface staining for CD86 was performed using antibodies from eBioscience and Miltenyi Biotec, respectively, and samples were acquired on a NovoCyte flow cytometer. Remaining cells were harvested, centrifuged, washed in PBS, snap-frozen in liquid nitrogen and stored at −80 °C until RNA extraction.

#### RNA extraction and gene-expression analysis

Three independent experiments were performed using transduced CD14+ monocytes differentiated into monocyte-derived dendritic cells. Total RNA was extracted from frozen cell pellets using the NucleoSpin® RNA kit from MACHEREY–NAGEL according to the manufacturer’s instructions. RNA quality was assessed before library preparation on TapeStation, and all samples retained for sequencing passed quality-control criteria. Stranded mRNA libraries were generated from 100 ng to 1 µg of total RNA using an Illumina-compatible ligation-based stranded mRNA preparation protocol. Libraries were sequenced on an Illumina NovaSeq X instrument using a NovaSeq X 1.5B flow cell to generate 100-bp paired-end reads.

#### Differential expression analysis

Bulk RNA-seq was performed on transduced monocyte-derived dendritic cells from three independent donors. Gene-level raw counts were analyzed in R using DESeq2 (v1.52.0) (*38*). The model included donor and overexpressed construct as covariates, with BFP used as the reference condition. Differential expression was computed for each candidate or control construct relative to BFP.

#### Hallmark gene set enrichment analysis

Pathway-level effects were quantified by preranked GSEA using fgsea v1.38.0 (*82*). For each construct, genes were ranked by DESeq2 log2 fold-change relative to BFP (*38*). Genes with mean normalized count below 20 were excluded from the ranked lists, and when multiple gene identifiers mapped to the same gene symbol, the entry with the strongest absolute log2 fold-change was retained (*38*). MSigDB Hallmark gene sets were retrieved with msigdbr v26.1.0, and all Hallmark pathways were tested with fgsea (*30*, *35*, *81*).

For each construct, P-values were adjusted across Hallmark pathways using the Benjamini-Hochberg method. Pathways were considered strongly modulated when adjusted P < 0.001 and absolute normalized enrichment score (NES) >= 2. Positive NES values indicate pathway activation relative to BFP, whereas negative NES values indicate repression. For the bubble plot, pathway color represents NES and point size represents absolute NES. Representative interferon-alpha response enrichment profiles were generated from the same ranked gene lists, and examples of leading-edge genes shared across selected profiles were annotated.

#### Flow cytometry

Approximately 0.2 × 10⁶ transduced monocyte-derived dendritic cells were collected 72 h (three days) after transduction, washed, and stained first for Live/Dead viability dye to exclude dead cells (Fixable Viability Dye eFluor® 780; Thermo Fisher Scientific; Cat# 65-0865-14) and second for the cell-surface markers CD86. Cells were incubated with anti-CD86 (clone IT2.2; Thermo Fisher Scientific/eBioscience, Cat# 12-0869-42, RRID: AB_10732345). Samples were acquired on a NovoCyte flow cytometer and analyzed with FlowJo v10.10.0. Transduced cells were identified by BFP expression: after sequential gating on cells (FSC-A/SSC-A), single cells (FSC-H/FSC-A) and live cells, the percentage of BFP⁺ (transduced) cells was quantified, and CD86 expression was assessed within the BFP⁺ population. CD86 activation is reported as the mean fluorescence intensity of CD86 on BFP⁺ cells. The full gating strategy and per-construct transduction efficiencies are shown in **fig. S4**.

### Building phylogenies of MIT_C, Patatin and TPR-S protein families

We built phylogenetic analyses for the proteins families to which MITD1, MAP3K15 and PLA2G6. For each human query gene, the curated ortholog set was downloaded from the NCBI Orthologs resource (NCBI Datasets), yielding 1700 (MITD1), 1670 (MAP3K15) and 3342 (PLA2G6) protein sequences (*83*). Orthologs were aligned using muscle (v5.3, -super5) and a conserved domain sub-region was manually extracted from the alignment to build a seed profile HMM of the protein domain of interest (MIT_C for MITD1, TPR-S for MAP3K15 and Patatin for PLA2G6) using pyHMMER (v3.4) (*75*, *78*, *84*). Each initial profile HMM was used as seed to perform five iterations of a domain-level iterative profile HMM search using pyHMMER (wrapping HMMER v3.4) against our database of bacterial, archaeal and eukaryotic proteomes (*75*, *78*).

At each iteration, per-domain hits were retained if they passed an independent E-value ≤ 10⁻¹⁰, bit score ≥ 50 and query (domain) coverage ≥ 50%; the aligned domain regions were extracted using seqkit (v2.13.0), made non-redundant by clustering at 95% identity and 95% coverage (MMseqs2 v18, easy-cluster, coverage-mode 0), aligned (using either muscle -super5 in case there were less than 2000 representative sequences at the iteration, or FAMSA (v2.4.1) otherwise) and rebuilt into the profile used to seed the next iteration (*69*, *84–86*). Final representative sets were realigned with muscle (-super5), gap-trimmed with ClipKIT (v2.12.1), and used to infer maximum-likelihood trees with IQ-TREE v2.4.0 under automatic ModelFinder substitution-model selection (BIC) and 1000 UltraFast Bootstrap replicates; trees were rooted, annotated with taxonomic and domain-architecture metadata, and visualized in iTOL (*84*, *87–91*).

*MITD1.* Iterative domain-level profile HMM search converged within two iterations, yielding a total of 1455 sequences. Sequences were clustered at 95% identity and 95% coverage using mmseqs easy-cluster, and representative sequences (n=797) were used to infer a maximum likelihood tree using IQTree under the Q.insect+I+G4 model (*84*, *87–91*).

*MAP3K15.* Iterative domain-level profile HMM search yielded a total of 2806 sequences after 5 iterations. The final tree comprised 886 representatives (clustered at 95% identity and 95% coverage using mmseqs easy-cluster) over 423 positions under the Q.pfam+F+G4 model (*84*, *87–91*).

*PLA2G6.* Iterative domain-level profile HMM search yielded a total of 49,272 sequences after 4 iterations. Domain-level sequences were clustered at 40% identity and 90% coverage using mmseqs easy-cluster and the final tree was inferred from the 1612 representatives over 883 positions under the Q.pfam+F+G4 model (*84*, *87–91*).

### Drawing the distribution of ancestral immune domains across eukaryotes

Each of the 993 EukProt v3 proteomes was dereplicated independently to remove intra-genome redundancy arising from duplicated assembly contigs and from alternative transcript isoforms. First, strictly identical protein sequences were dereplicated with SeqKit rmdup (version 2.8.0), retaining the first occurrence (*53*, *85*). Remaining sequences were then clustered with MMseqs2 easy-cluster (version 17.b804f) at a minimum sequence identity of 95% and a minimum alignment coverage of 40% of the shorter sequence (--min-seq-id 0.95 -c 0.4 --cov-mode 1), grouping isoforms and fragments that share a subset of domains at high identity (*69*). In parallel, when proteins carried reliable gene-level annotation in their headers (e.g. when for certain proteomes originating from RefSeq genomes), they were grouped by gene identity (*65*). Such gene-level metadata was available for 283 of the 993 datasets. When dereplicating protein sequences, the longest member of each cluster was retained as the representative.

The dereplicated set of protein sequences were then annotated with pyhmmer (version 0.12.0, cut-ga, profile HMM coverage greater or equal to 0.20) using the profile HMM included in AncestralImmuneFinder (*75*, *78*).

The results are aggregated by eukaryotic clade to match the topology present in The Comparative Set (TCS) tree provided by Eukprot v3. [Eukprot REF]. We curated this tree by removing branches if they were badly positioned (n=2 branches), when corresponding genomes did not have NCBI TaxID (n=3 branches) or when the only taxonomic level available was genus (n=2 branches). We used this topology to aggregate genomes in higher taxonomical rank, starting from phylum and going up to family when higher rank were not defined. Finally, we added Bacterial and Archaeal branches to this tree. We pruned the remaining branch when they represented less than 5 genomes in Eukprot. Overall, we obtained a tree with 37 leaves, depicted in **Fig. 4D**.

### Building a curated set of profile HMM modeling ancestral immune domains for AncestralImmuneFinder

To detect ancestral immune domains across the tree of life, we assembled a curated library of profile HMMs modeling domain families that are shared between prokaryotic and eukaryotic immune systems and contribute to immunity in both. Profiles were drawn from four sources — the Pfam database, DefenseFinder, TIAMMAt and purpose-built HMMs constructed from structure- and alignment-guided seed alignments — and each was manually inspected and, where needed, rebuilt or trimmed to represent a single ancestral immune domain family (*52*, *67*, *76*, *77*, *92*). The final library comprises 1,145 profile HMMs grouped into 14 families: NLR/STAND (1,085: 12 nucleotide-binding STAND profiles plus 1,073 repeat profiles), Death-fold domains (26; e.g. Death, CARD, DED, PYRIN), TIR (10), cGAS/DncV-like nucleotidyltransferases (cGLR, 10), STING (3), Argonaute/PIWI (2), gasdermin (2), and one profile each for Schlafen, SIR2, Viperin, PNP, Patatin, MIT_C and TPR-S. Every profile is calibrated with a per-profile gathering (GA) score: the curated Pfam/DefenseFinder GA threshold was reused when present, and set de novo otherwise.

### Characterization of Schlafen/AlbA2 domain-containing proteins

Homologs of the SLFN_AlbA_2 family were collected by searching the Pfam profile HMM modeling this family (SLFN_AlbA2, PF04326) against our database of genomes with pyhmmer (v0.12.1 and HMMER v3.4); matches scoring above the profile’s GA score threshold and covering ≥30% of the profile HMM were kept (n=17,455 proteins), and the aligned domain regions were extracted with SeqKit (v2.8.0, n=16,261 regions) (*75–78*). Regions were clustered with MMseqs2 (easy-cluster, cov-mode 0, 50% identity, 90% coverage) and yielded n=2589 representative sequences that were aligned with muscle (v5.3, -super5), and trimmed with ClipKIT (v2.12.1) (gappy mode, gap threshold 0.999) (*69*, *87*). A maximum-likelihood tree was inferred with IQTree (v3.1.2) using the substitution model VT+I+G4 identified using ModelFinder, and assessing tree branch support using UltraFast Bootstrap (1000 replicates) (*89*, *90*, *93*). Domain architectures of representative homologs were annotated against Pfam (v38) with HHpred: for each protein a query alignment was built with five HHblits iterations (HH-suite3, inclusion E-value 1e-3) against UniRef30 (2023_02), secondary structure was added with PSIPRED, and the profile was compared to the Pfam v38 HMM database with HHsearch (HH-suite3), keeping hits with probability ≥80 (*76*, *77*, *94*, *95*).

### Characterization of the repertoire of ancestral immune genes from *Dictyostelium discoideum* AX4

The RefSeq proteome of *Dictyostelium discoideum* AX4 (assembly GCF_000004695.1) was scanned with the AncestralImmuneFinder profile-HMM library and aggregation rules for multi-domain systems (NLR) (*65*). Each profile was searched with pyhmmsearch (pyhmmer v0.12.1, HMMER v3.4) using the profile’s curated gathering thresholds (--cut-ga) and requiring ≥30% profile HMM coverage; proteins satisfying both criteria were retained as candidate ancestral immune genes (15 loci) (*75*, *78*). Each candidate was then characterized for remote homology by HHpred: a query alignment was built with five HHblits iterations (inclusion E-value 1e-3) against UniRef30 (2023_02) and compared to the Pfam v38 HMM database with HHsearch (HH-suite3), retaining matches with probability ≥80 (*76*, *77*, *94*, *95*).

### MITD1 effects on viral infections and cell toxicity

#### Cells

Human embryonic kidney 293T cells (ATCC, cat. CRL-3216).

#### Viruses and viral infections

- Viral productions: For retroviral (MLV and HIV) production, 293T cells were transfected by calcium phosphate method with plasmids encoding the packaging plasmid (HIV: GagPol 8.2 (Didier Trono, Addgene 12263), which includes most viral accessory genes; MLV: pTG5349(*96*), the genome plasmid (HIV-GFP: pRRL-GFP (Didier Trono, Addgene 12252); MLV-GFP: pTG13077 , and the envelope plasmid (VSVg: pMD2.G (Didier Trono, Addgene 12259)) at ratios of 2:2:1. Two days post transfection, the viral supernatant was filtered through a 0.45-μm diameter filter or purified by ultracentrifugation. SINV, VSVΔg:VSVg and HSV-1 viral stocks were produced from 293T cells. For VSV, we made a new construct VSVΔg:VSVg-GFP based on the previously available VSVΔg:VSVg-RFP(*97*). For SINV and HSV-1, we used SINV-mCherry (*98*) and HSV-1-GFP (i.e. Herpes Simplex virus 1, KOS strain with VP26 fused to GFP (*99*).

- Cells expressing MITD1 or control: HEK293T cells were seeded on poly-L lysine coated 96 well plates at 2 x 10^4^ cell/well then transfected via calcium phosphate transfection the next morning with 200ng of either pTRIP-empty-BFP (i.e. empty vector or control) or pTRIP-MITD1-BFP, cloned from the original plasmid (Nicolas Manel, Addgene 102589). The media was changed 6 hours post transfection.

- Viral infections: Cells were infected 24 hours post transfection and harvested at varying times post infection depending on the virus: MLV:VSVg (48h), HIV:VSVg (24h), SINV (24h), HSV-1 (24h), or VSVΔg:VSVg (6h). All viral infections were done at an MOI of ∼0.5 such that 20-50% of cells were GFP or mCherry positive at the time of harvest. For SINV infections, HEK293T cells were seeded on collagen coated plates instead of poly-L lysine.

Flow Cytometry: Cells were fixed with 4% paraformaldehyde for flow-cytometry analyses using a MACSQuant cytometer (SFR BioSciences) and quantified transfected (BFP+), virus-infected (mCherry+ or GFP+), and transfected infected (BFP+GFP+, BFP+mCherry+) living cells to assess antiviral effect.

- To assess the effect of MITD1 on the late phases of HIV-1 replication, the HIV:VSVg-GFP plasmids were cotransfected along with empty-BFP or MITD1-BFP plasmids, and supernatant was collected 2 days post-transfection to quantify reverse transcriptase (RT) activity.

Each condition was performed in technical duplicates, and the experiments were performed in 3-4 independent biological replicates.

#### Retrovirus HIV-1 titration by RT activity

The presence of HIV:VSVg-GFP pseudoviruses were quantified by measuring reverse transcriptase (RT) activity of the supernatant as in (*100*) . Briefly, supernatant was harvested and lysed in a homemade lysis buffer (0.25% Triton X-100, 50 mM KCl, 100 mM Tris−HCl pH 7.4, 40% glycerol) and 0.4 U/μL RiboLock RNase inhibitor (Thermo Scientific). The viral lysates were then diluted in H2O and added to the RT-qPCR mix: 35 nM bacteriophage MS2 RNA (Roche) as a template for RT, 100 nM of each primer (5’-TCCTGCTCAACTTCCTGTCGAG-3’ and 5’-CACAGGTCAAACCTCCTAGGAATG-3’) and Takyon No ROX SYBR 2X MasterMix blue dTTP buffer (Eurogentec) in a total reaction volume of 20 μL. Purified RT enzyme (Abnova) was used to make the standard curve. The RT−qPCR reaction was carried out in a Bio-Rad CFX96 cycler with the following parameters: 42 °C for 20 min, 95 °C for 5 min and 40 cycles (95 °C for 5 s, 60 °C for 30 s and 72 °C for 15 s).

#### Viability measurement

HEK293T cells were seeded on poly-L lysine coated 96-well plates at 2 x 10^4^ cells/well and transfected the following morning with plasmids encoding human MITD1 or the empty vector control via calcium phosphate transfection. Cell viability was assessed 24 hours later by measuring adenosine triphosphate (ATP) levels using the CellTiter-Glo Luminescent Cell Viability Assay (Promega). Treatment with 0.1% Triton-X was used as a positive control for loss of cell viability/cell death. The luminescence of ATP activity was quantified using a LUMIstar Omega Luminescence Plate Reader.

### Reanalysis of cyclic-dinucleotide transcriptomics in Drosophila

Publicly available RNA-seq data from adult *D. melanogaster* and *D. serrata* injected with cyclic dinucleotides were obtained from Cai et al. (*49*). Each species comprised three conditions — Tris vehicle control, 3′,2′-cGAMP, and c-di-GMP with three biological replicates per condition (18 libraries total). Raw sequencing data were retrieved from the Genome Sequence Archive (National Genomics Data Center, China National Center for Bioinformation) under accession CRA011428.

Raw RNA-seq reads were processed using the nf-core/rnaseq pipeline (v3.22.0) implemented in Nextflow (*101*). In brief, adapter trimming and quality filtering were performed using the pipeline default settings, and transcript abundance was quantified with Salmon in quasi-mapping mode against the corresponding RefSeq transcriptomes of *D. melanogaster* (GCF_000001215.4, Release 6 plus ISO1 MT) and *D. serrata* (GCF_002093755.2, Dser1.1) (*82*). Gene-level abundance estimates generated by Salmon were used for all downstream analyses. Differential expression was analysed with DESeq2 (*38*). For each species, a model of the form ∼ condition was fitted with the Tris control set as the reference level. Genes were pre-filtered to retain those with more than five counts in at least three libraries. Each cyclic-dinucleotide condition (3′,2′-cGAMP, c-di-GMP) was then contrasted against the Tris control using the DESeq2 negative-binomial Wald test, with p-values adjusted for multiple testing by the Benjamini–Hochberg procedure (*38*). Maximum-likelihood-estimate (MLE) log₂ fold-changes were used as the primary effect-size estimate. Per-sample normalized expression was extracted as DESeq2 normalized counts (counts(dds, normalized = TRUE)), values are shown as individual replicates with the group mean ± standard deviation (n= 3), and the significance of each cyclic-dinucleotide versus Tris comparison is annotated directly from the DESeq2 Wald test (Benjamini–Hochberg-adjusted) (*38*).

### Viral-infection microarray reanalysis

Raw Affymetrix CEL files were reanalysed from GEO (*102*): infected arrays from GSE31542 (Flock House virus, 48/72 h; Sindbis virus, 4/8 d; n = 3 each) and Tris-injected control arrays from GSE2828, all on the same DrosGenome1 platform (GPL72). The 18 CELs were co-normalized with MAS5 (affy::mas5). “Normalized expression (MAS5)” is the MAS5 single-array expression value for the iPLA2-VIA probe (142906_at). Each infected timepoint was contrasted against the 48 h Tris controls with limma (moderated t-test, Benjamini–Hochberg-adjusted) on the log₂ MAS5 values, while the linear MAS5 intensities are plotted per replicate (*103*).

### Reagent availability statement

Reagents are accessible upon request to.

## Acknowledgements

We thank members of the MDM lab for their useful comments on earlier versions of the manuscript. We thank members of the U932 and of the Poirier team for useful discussions. We thank the members of the LP2L/HIVE team (CIRI), in particular Andrea Cimarelli and Xuan-Nhi Nguyen for support with the ENS-Lyon BSL-2 and viral infections, as well as Laura Guiguettaz, Emiliano Ricci, and Léa Gaucherand for help with setting up SINV infections. We acknowledge the contribution of the SFR Biosciences (UAR3444/CNRS, US8/Inserm, ENS de Lyon, UCBL) ANIRA cytometry platforms, especially Véronique Barateau, Estelle Devevre and Sébastien Dussurgey for their assistance.

## Data and Code Availability

The AncestralImmuneFinder software can be accessed via the git repository at https://gitlab.pasteur.fr/mdm-lab/ancestral_immune_finder

### Funding

H.V, M.H., F.T., A. H., J.C. and A.B. are supported by ERC Starting Grant (PECAN 101040529), Vallee Scholar award, core funding from the Institut Pasteur. L.E. and X.L. are supported by the CNRS. J.K. is supported by EMBO ALTF 1031-2025. M.H. and E.Z.P. are supported by an ERC Starting Grant (STEMGUARD 101075865). E.Z.P is supported by Inserm. E.L.R is supported by the SFRI Graduate Plus program. H.V., M.H., J.K., A.H., F.T., J.E., J.P.P.A., V.B.C., E.L.R., F.R., L.E., C.M., J.L.I., J.C., E.Z.P. and A.B. are members of the EvoCure consortium that receive financial support from Agence Nationale de la Recherche under France 2030 bearing the reference ANR-24-RRII-0005, on funds administered by Inserm. Funders did not play any role in the study design, data collection and analysis, decision to publish, or preparation of the manuscript.

## Supplementary Materials

### Supplementary Figures

**Figure S1.**
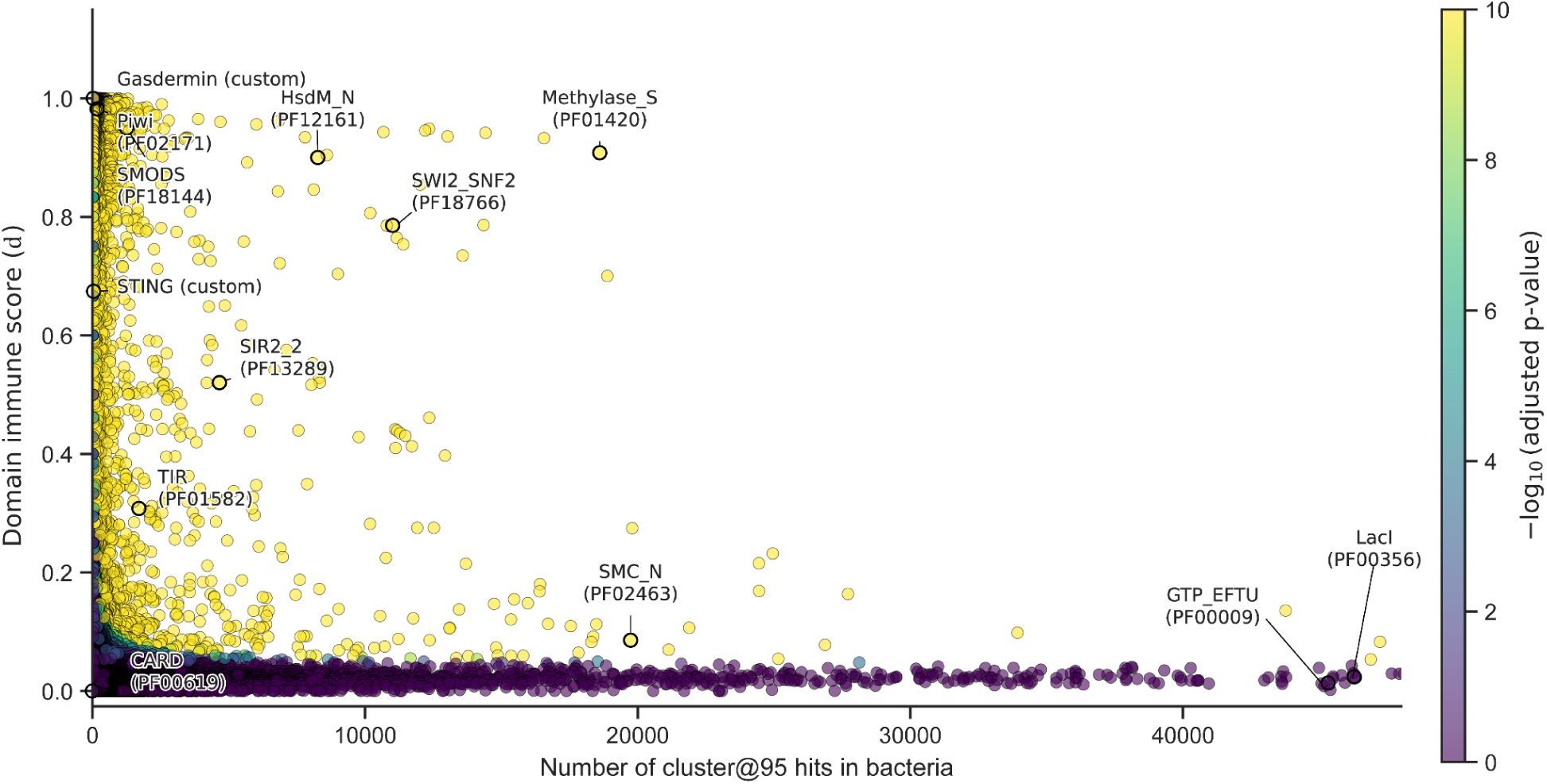
Distribution of domain immune scores as a function of the number of bacterial hits for all the protein domain families considered in this study. Each data point corresponds to a protein domain family defined as the set of proteins captured by a profile HMM from Pfam, DefenseFinder, or a custom database of profiles. Bacterial proteins (cluster@95) are assigned to a curated set of bacterial immune proteins, and each protein domain family is assigned a domain immune score (*d*) based on the fraction of immune bacterial cluster@95 proteins over the total amount of annotated bacterial cluster@95 proteins (methods). Domain families that capture specifically bacterial immune proteins such Methylase_S (PF01420), SWI2_SNF2 (PF18766) or HsdM_N (PF12161) are assigned a higher domain immune score (tending towards 1.0 when only bacterial immune proteins are captured). This is also the case of domain families such as Piwi (PF02171), SMODS (PF18144), TIR (PF01582) or SIR2_2 (PF13289) that annotate specifically immune proteins in bacteria, and capture immune proteins in eukaryotes. On the contrary, profiles that are either eukaryotic-specific, e.g. CARD, PF00619); capturing non-immune proteins in bacteria, e.g. GTP_EFTU (PF00009) or LacI (PF00356); or capturing both non-immune and immune proteins in bacteria (e.g. SMC_N, PF02463) have a lower domain immune score (tending towards 0.0 when no bacterial immune proteins are found as part of the family).

**Figure S2.**
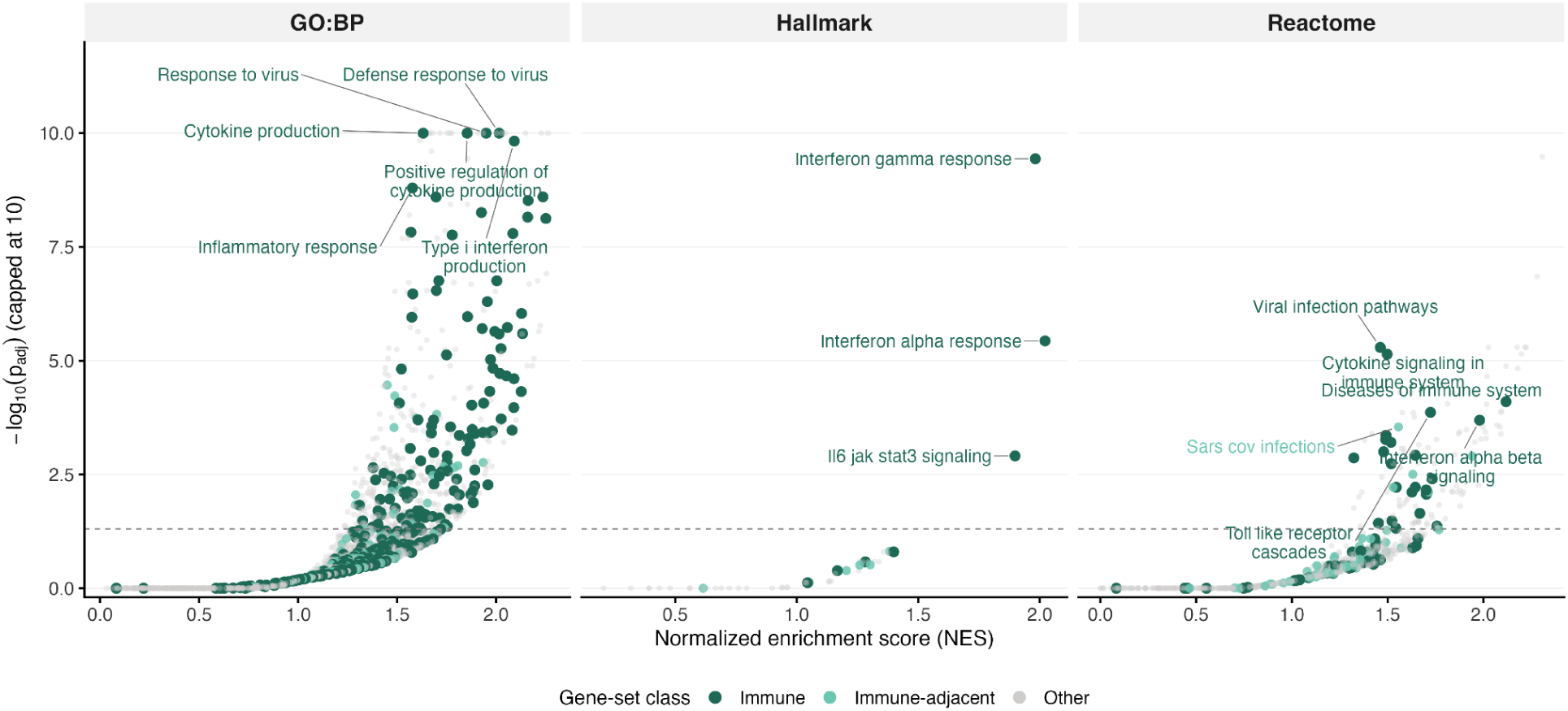
Ranked gene set enrichment analysis with three databases. Gene set enrichment analysis (fgsea) of all scored human genes ranked by their ancestral immune score, tested against three MSigDB collections: Gene Ontology Biological Process (GO:BP; the collection shown in main Fig. 1D), the Hallmark collection, and Reactome. The ranking (ancestral immune score, genes with a zero score excluded, restricted to genes with more than 30 bacterial hits) and all fgsea parameters (minimum set size 15, maximum 500, positive score type, 10,000 permutations, seed 42) are identical across the three collections and identical to the main-figure analysis. Each point is one tested gene set, plotted by its normalized enrichment score (NES, x-axis) against the Benjamini-Hochberg-adjusted enrichment significance (-log10 adjusted P, y-axis; adjusted within each collection). Points are coloured by a keyword classification of the gene-set name into Immune (dark green), Immune-adjacent (light green) or Other (grey), using the same classifier applied to GO:BP in the main figure. The dashed line marks adjusted P = 0.05. The most significant immune and immune-adjacent gene sets in each collection are labelled. The y-axis is shared across the three panels and capped at -log10 adjusted P = 10 (a few GO:BP terms reach higher values; fgsea was run with eps = 0, giving full-precision P-values). Related to Fig. 1D.

**Figure S3.**
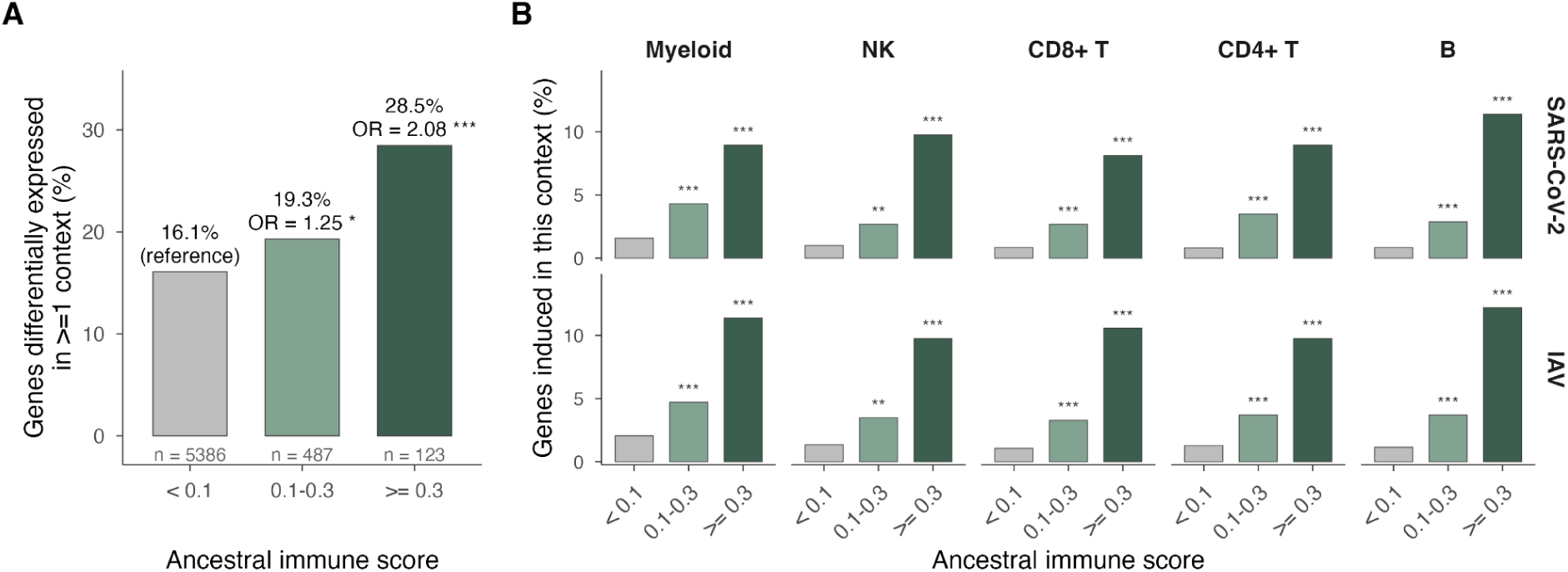
Association between ancestral immune score and viral transcriptional response. **A.** Percentage of genes called differentially expressed in either direction (FDR < 0.05 and |log2 fold-change| ≥ 2) in at least one of the ten (cell lineage × virus) contexts, across ancestral immune score bins. Main Fig. 2B scores induction only. The association is weaker when repression is also counted. Odds ratios are from one-sided Fisher’s exact tests against the <0.1 bin, Benjamini-Hochberg-adjusted across bins; n below each bar is the number of genes in the bin. **B.** Percentage of genes induced (FDR < 0.05, log2 fold-change ≥ 2) within each individual lineage × virus context, the ten contexts that main Fig. 2B collapses into “induced in ≥ 1 context”. The score-dependent increase is monotonic in all ten contexts and significant in every one of the twenty bin comparisons (one-sided Fisher’s exact test versus the <0.1 bin of the same context, Benjamini-Hochberg-adjusted across all twenty tests; all adjusted P < 3 × 10⁻³). The effect is present in every lineage but is weakest in myeloid cells (odds ratios 2.4–6.1) and strongest in B cells (3.3–15.2), indicating the collapsed signal in Fig. 2B is not driven by any single cell type. Score bins are mutually exclusive, as in main Fig. 2B: every gene falls in exactly one of the <0.1, [0.1, 0.3), or ≥0.3 bins. Gene numbers are constant across contexts (n = 5,386 / 487 / 123) because the analysis is restricted to genes with a valid test in all ten contexts. P-values: * < 0.05, ** < 0.01, *** < 0.001. Related to Fig. 2B.

**Figure S4.**
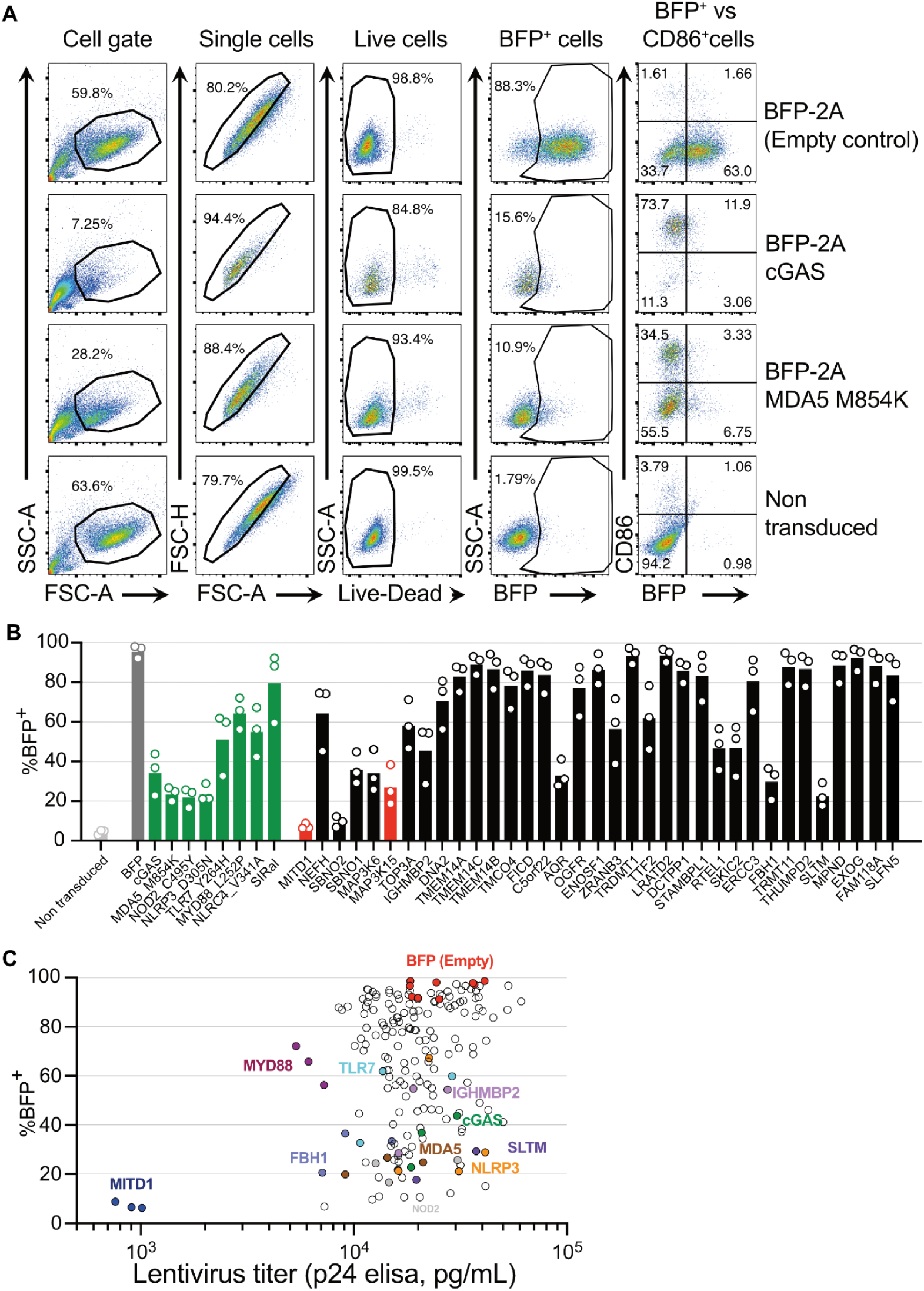
Gating strategy, transduction efficiency and lentivirus production. **A.** Representative gating strategy for the screen and MAP3K15 mutants experiments. From left to right: cells (SSC-A vs FSC-A), single cells (FSC-H vs FSC-A), live cells (SSC-A vs Live/Dead), transduced BFP⁺ cells (SSC-A vs BFP), and CD86 activation within BFP⁺ cells (CD86 vs BFP, quadrant gate). Rows show four representative conditions: BFP-2A empty control, cGAS, MDA5(M854K) and non-transduced cells; percentages give the fraction of events in each gate. **B.** Transduction efficiency (percentage of BFP+ cells) for every construct in the screen, measured 72 h after transduction of monocyte-derived dendritic cells. Bars show the mean; points show individual donors (n = 3). Negative controls (non-transduced, BFP) are grey, positive controls green and test candidates black; MITD1 and MAP3K15, the two candidates highlighted throughout, are shown in red. **C.** Transduction efficiency (percentage of BFP+ cells) versus lentivirus titer (p24 concentration by ELISA, pg/mL; log scale) for each construct and donor; selected constructs are labelled. MITD1 is a clear outlier, giving both the lowest lentivirus titer and the lowest transduction efficiency, consistent with its interference with lentiviral vector production. These transduction-efficiency and lentivirus-production values are summarized as the greyscale bars in Fig. 2F.

**Figure S5.**
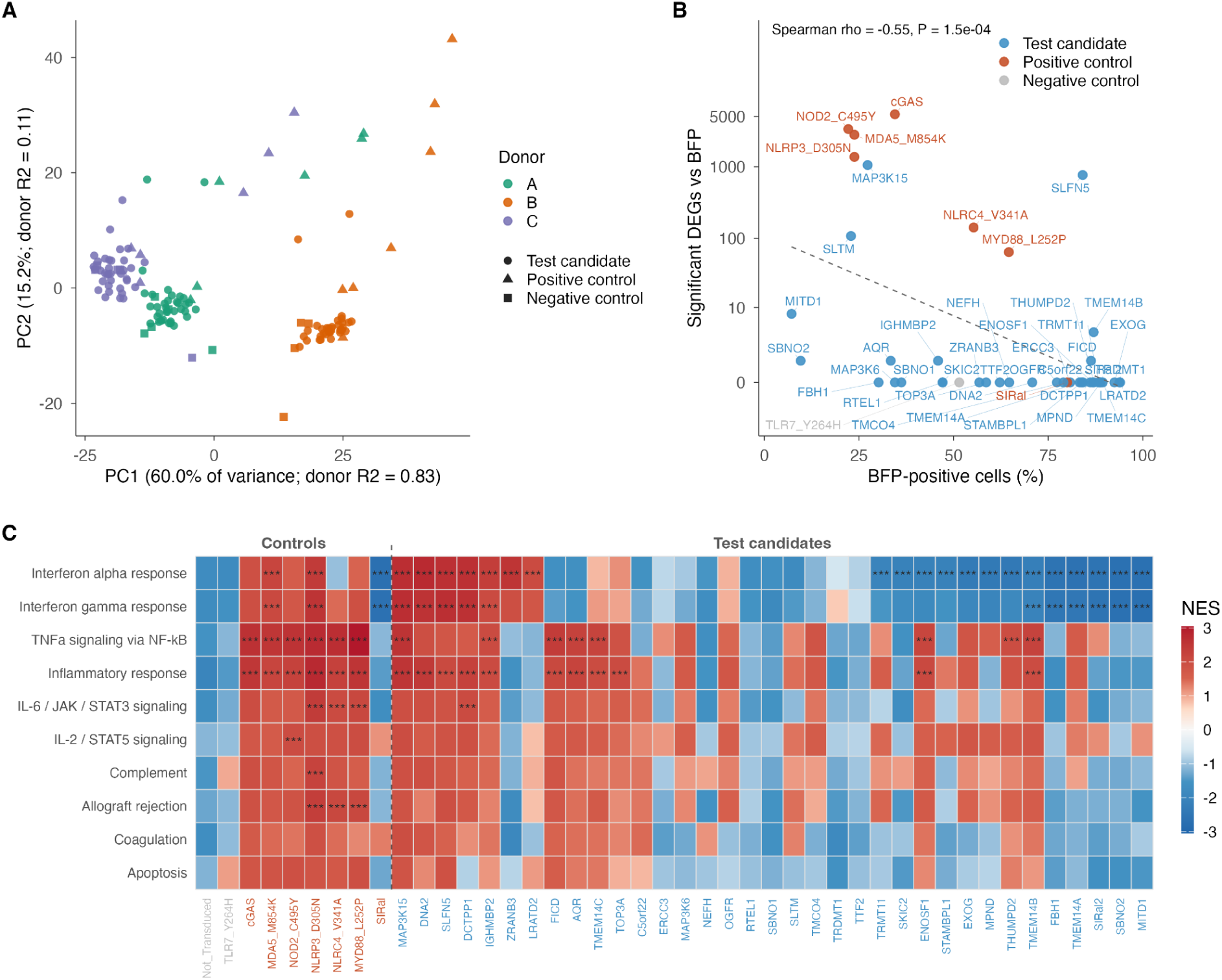
RNA-Sequencing analyses of the overexpression screen. **A.** Principal-component analysis of all 140 sequenced samples, computed on variance-stabilised counts over the 500 most variable genes; colour indicates donor and symbol indicates the construct’s role. The two sources of variance separate onto different components: donor accounts for most of PC1 (60.1% of total variance, donor R2 = 0.83) and almost all of PC3 (11.9%, R2 = 0.96), whereas PC2 (15.2%, donor R2 = 0.11) is an activation axis along which the positive controls (cGAS, MDA5 M854K, NOD2 C495Y, NLRP3 D305N) are displaced from the bulk of the screen. This is the structure the Donor + Candidate design assumes: donor is a large but separable nuisance component, blocked in the model, with every contrast taken within donor against the BFP baseline. **B.** Transduction efficiency (percentage of BFP-positive cells by flow cytometry) versus the number of significant differentially expressed genes (DESeq2 versus BFP, adjusted P < 0.05 and absolute log2 fold-change at least 1) for each construct. The two are negatively correlated (Spearman rho = -0.55, P = 1.5 x 10-4, n = 43): the constructs with no detectable transcriptional effect are the best transduced (for example EXOG 92.5%, DCTPP1 86.1% BFP-positive), while every strong responder sits at low efficiency (cGAS 34.5%, MAP3K15 27.3%, MITD1 7.2%). Candidates without an effect are therefore not transduction failures, and the screen’s negatives can be read as genuine negatives; the inverse relationship is consistent with strong immune activation reducing the recovery of transduced cells rather than with a failure to express. SLFN5 is a notable exception, combining high transduction (84.1%) with a strong transcriptional response (768 differentially expressed genes). Colours indicate construct role, as in A. **C.** Normalized enrichment scores (NES) for the ten immune Hallmark pathways, the “Immunity” group drawn in red on the main bubble plot (Fig. 2F), across every construct in the screen. Constructs are in the same left-to-right order as Fig. 2F (negative and positive controls pinned left of the dashed line, then test candidates ordered by combined interferon and inflammatory NES); construct labels are coloured by role (blue test candidate, red positive control, grey negative control). Fill is the NES on a blue-red diverging scale (red, positive, pathway activation; blue, negative, repression), on the same palette as the Fig. 2F bubbles. Stars are shown only for cells with absolute NES at least 2 (the effect-size threshold used to draw a bubble in Fig. 2F) and a significant Benjamini-Hochberg-adjusted P-value. * P < 0.05, ** P < 0.01, *** P < 0.001 Related to Fig. 2D**-F**.

**Figure S6.**
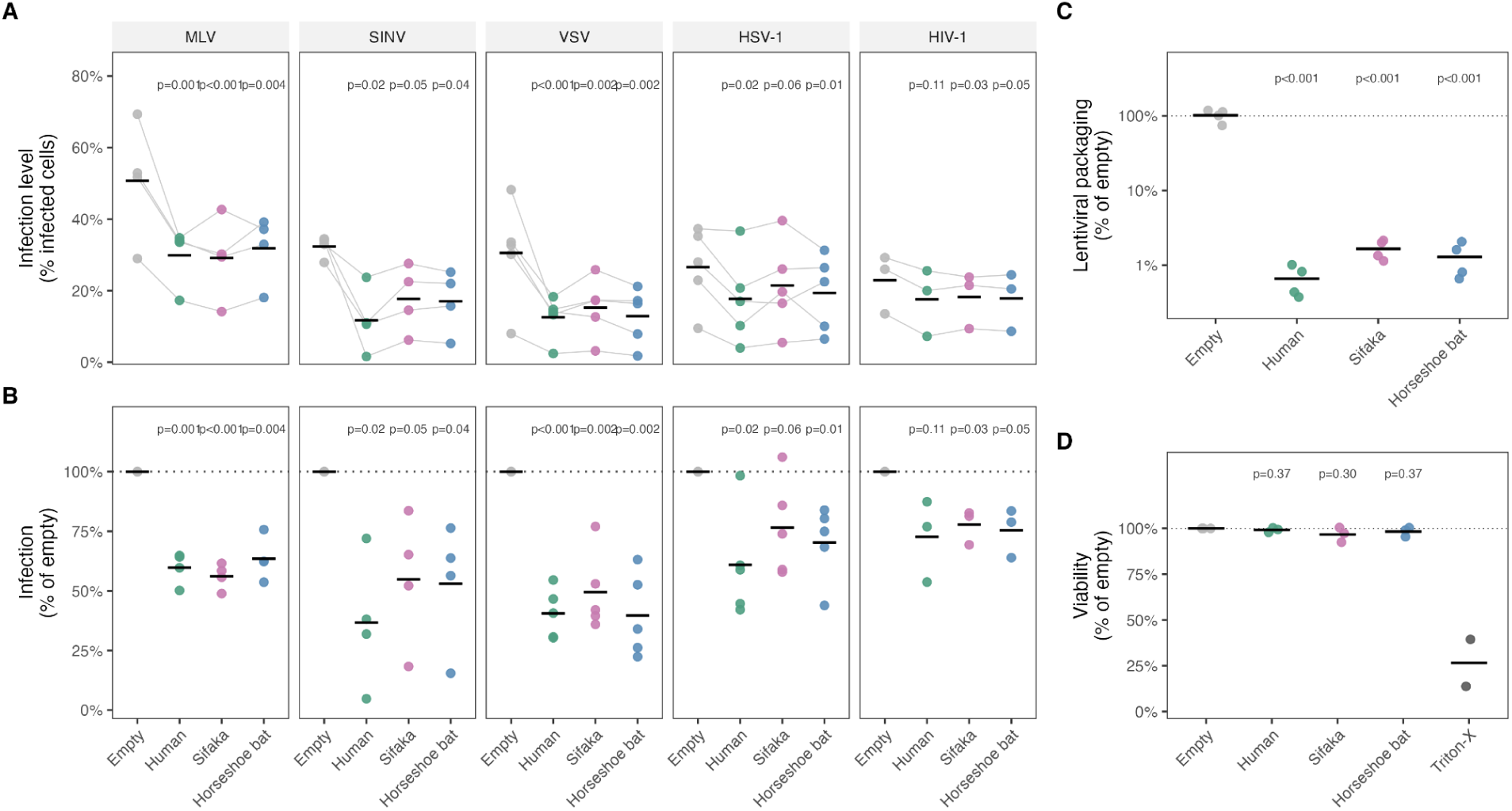
MITD1 antiviral activity and suppression of lentiviral vector production. **A.** Raw infection level (percentage of infected cells) in HEK293T cells overexpressing empty vector, human MITD1, sifaka MITD1 or horseshoe-bat MITD1, then challenged with each of five reporter viruses (MLV, SINV, VSV, HSV-1, HIV-1). Thin grey lines connect the same biological replicate across conditions (paired design); black crossbars are per-condition means. P-values above each condition are the paired ratio t-test versus the empty control (one-sample t-test of the empty-normalised value against 100%). **B.** The same data normalised to the paired empty control (percentage of empty; dotted line at 100%). **C.** Lentiviral vector packaging, measured as packaged-genome abundance by qPCR and expressed as percentage of the empty control (log10 scale; dotted line at 100%). Overexpression of MITD1 from any of the three species suppresses packaging by roughly two orders of magnitude (human about 154-fold, sifaka about 61-fold, horseshoe bat about 79-fold; paired ratio t-test versus empty on log10 fold-change, all P<0.001). Points are individual biological replicates; colour indicates species (grey empty, green human, pink sifaka, blue horseshoe bat). Virus names: MLV, murine leukaemia virus; SINV, Sindbis virus; VSV, vesicular stomatitis virus; HSV-1, herpes simplex virus 1; HIV-1, human immunodeficiency virus 1 (VSV-G pseudotyped). **D.** Cell viability (CellTiter-Glo ATP luminescence) in HEK293T cells 24 h after transfection with empty vector or MITD1 from each species, expressed as percentage of the empty control (dotted line at 100%); 0.1% Triton-X (dark grey) is a cell-death positive control. None of the three orthologs reduces viability relative to empty vector (human 99%, sifaka 97%, horseshoe bat 98% of empty; paired ratio t-test versus empty, all P > 0.2). The reduced infection and lentiviral packaging in A-C are therefore not a consequence of overexpression toxicity. Related to Fig. 3C and 3D.

**Figure S7.**
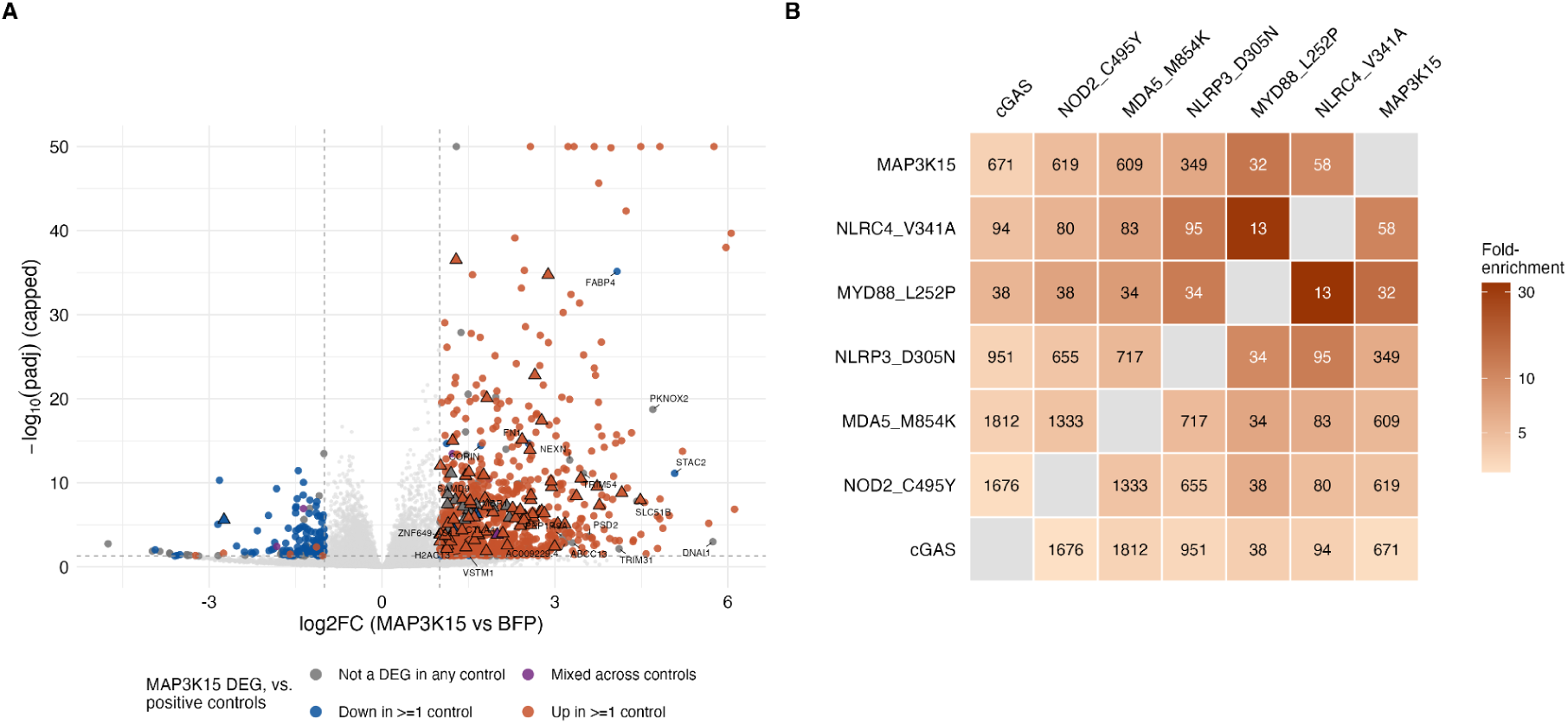
Transcriptional response to MAP3K15 overexpression. **A.** Volcano plot of the MAP3K15-versus-BFP contrast (log2 fold-change against capped minus log10 adjusted P-value). Coloured points are MAP3K15 DEGs, coloured by whether the same gene is a same-direction true DEG in one or more of the positive controls (up in at least one control (red), down in at least one control (blue), mixed across controls (purple)) or in none (gray). Black-bordered triangles are interferon-stimulated genes (ISGs). Labelled genes are the top ten MAP3K15-specific up genes and the top ten discordant up genes by fold-change. **B.** Pairwise DEG concordance among MAP3K15 and the positive controls. Fill colour is the fold-enrichment of shared same-direction DEGs over that control’s genome-wide same-direction-DEG rate (one-sided Fisher’s exact test), and the number is the raw count of genes that are true DEG and up in both. Controls are hierarchically clustered; MAP3K15 is pinned as the last row and column, outside the clustering, as a fixed reference. Related to Fig. 2F.

**Figure S8.**
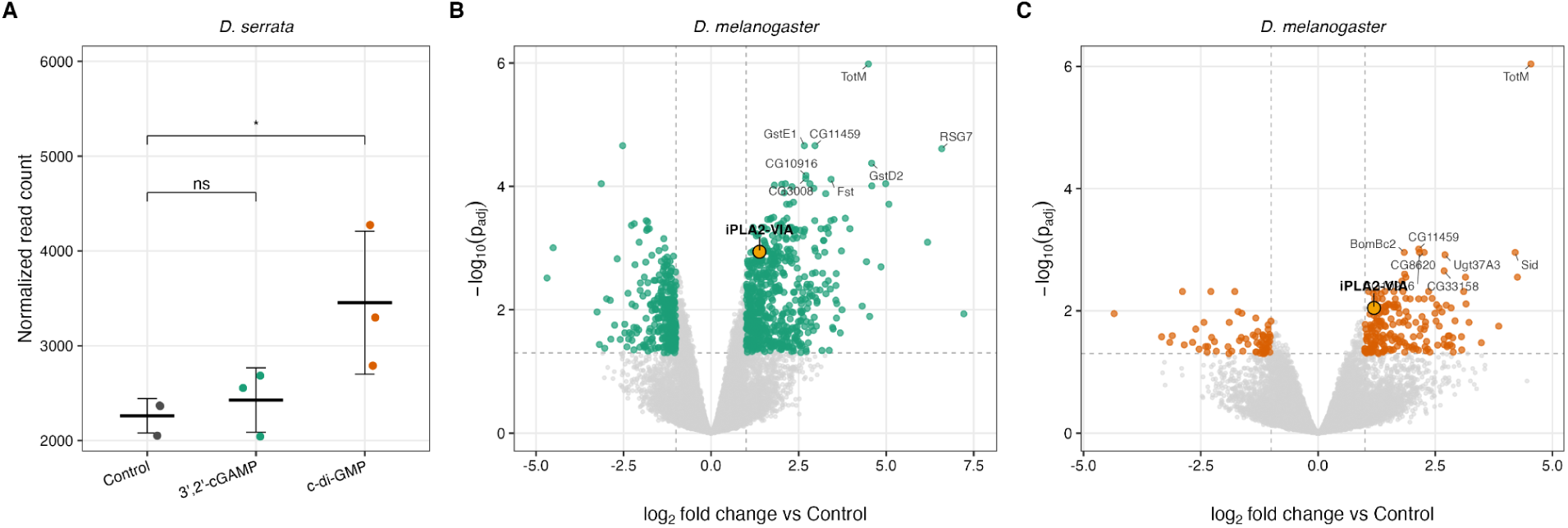
iPLA2-VIA transcriptional responses in Drosophila upon cyclic dinucleotide injection or viral infection. **A.** iPLA2-VIA normalized read counts in Drosophila serrata after injection of the cyclic dinucleotides 3’,2’-cGAMP or 2’,3’-c-di-GMP, or Tris buffer as a control (labelled Control in the figure) (RNA-seq, reanalysed here). This is the D. serrata counterpart to the D. melanogaster panel in the main figure, shown in the same style. Points are biological replicates; the black crossbar is the mean and error bars are standard deviation; brackets show the DESeq2 Wald test versus Control (Benjamini-Hochberg-adjusted). In D. serrata, iPLA2-VIA is induced specifically by 2’,3’-c-di-GMP (P-adjusted = 0.021) and not by 3’,2’-cGAMP (P-adjusted = 1), mirroring the species-specific cyclic-dinucleotide response reported for the antiviral gene programme. **B.** Genome-wide differential expression at the latest FHV timepoint (72 hours after Flock House virus infection) versus Control, from an Affymetrix DrosGenome1 microarray reanalysis (joint MAS5 normalization, limma moderated t-test). Each point is one probe set; grey points are not differentially expressed, coloured points pass adjusted P < 0.05 and absolute log2 fold-change at least 1, and the iPLA2-VIA probe (142906_at) is highlighted in orange. The most strongly induced named genes are labelled. iPLA2-VIA sits among the virus-induced genes. **C.** The same for the latest SINV timepoint (8 days after Sindbis virus infection) versus Control. ns not significant, * P < 0.05, ** P < 0.01, *** P < 0.001. The infected samples (GSE31542) and the Tris controls (GSE2828) come from different studie, so genome-wide significance in B and C is confounded with batch; the induction of iPLA2-VIA specifically is corroborated by the cyclic-dinucleotide RNA-seq (panel A and Fig. 3J) and by the per-probe infection time course (Fig. 3K).

**Figure S9.**
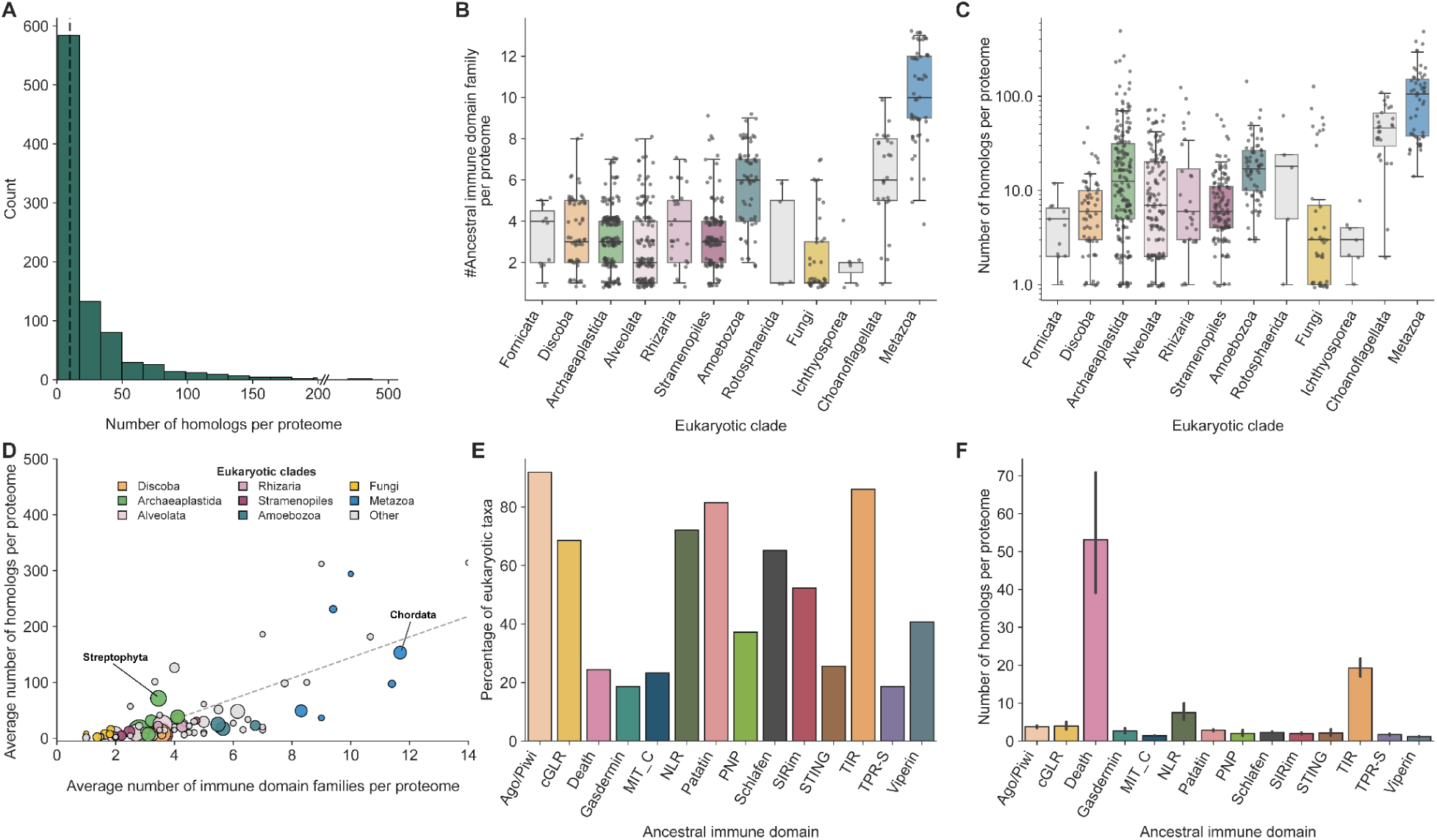
Distribution of ancestral immune domains across eukaryotic proteomes. **A.** Distribution of the number of ancestral immune proteins per proteome across all analyzed eukaryotic proteomes. The dashed vertical line marks the mean; the x-axis is broken to accommodate the small number of gene-rich outlier proteomes. Most proteomes carry few ancestral immune genes, with a long right tail. **B.** Number of distinct ancestral immune domain families per proteome, grouped by eukaryotic clade. Boxes show the median and interquartile range with whiskers; overlaid points are individual proteomes. **C.** Number of ancestral immune proteins (homologs) per proteome by eukaryotic clade, same clades and box conventions as in panel B, on a log-scaled y-axis. **D.** Mean number of ancestral immune homologs per proteome versus mean number of ancestral immune domain families per genome, one point per eukaryotic taxon. Point size is proportional to the number of genomes in the taxon and color denotes the higher-order eukaryotic clade (legend). The dashed line is the fit of a linear mixed-effects model (number of homologs per genomes as function number of distinct ancestral domain families per genome, random intercept per eukaryotic clade). **E.** Percentage of eukaryotic taxa encoding at least one homolog of each ancestral immune domain family. **F.** Mean number of homologs per genome for each ancestral immune domain; error bars are bootstrapped 95% confidence intervals.

### List of Supplementary Tables

**Table S1. Domain immune score of all protein domain families studied here**. Protein domain families, as defined by profile HMM available in Pfam, DefenseFinder and a inhouse database of profile HMM, are assigned a domain immune score (*d*) measuring the fraction of bacterial immune proteins over the total number of bacterial proteins belonging to the family.

**Table S2. List of ancestral immune proteins from *H. sapiens* and *A. thaliana* described in the literature prior to this study** List of immune proteins from *H. sapiens* and *A. thaliana* that were described in the literature to share a domain involved in known bacterial immune proteins. Whether the homology of each ancestral immune protein to bacterial immune proteins can be detected using profile HMM from our dataset is also provided.

**Table S3. Ancestral immune score and immune-gene annotation of *H. sapiens* and *A. thaliana* genes with detectable homology to bacteria** Ancestral immune score and immune-gene annotation for scored genes. One row per gene passing the eligibility filter (>30 bacterial homologs), deduplicated, with its ancestral immune score, number of bacterial homologs, best-matching antiphage-defense profile, and immune-gene classification from independent sources. For *H. sapiens*, classification combines GO, Reactome and InnateDB. For *A. thaliana*, it is the GO Biological Process defense response. Two tabs (*H. sapiens*, n=9855 genes; *A. thaliana*, n=14,253 genes). Related to Fig. 1C and 1F.

**Table S4. GO:BP gene-set enrichment of the ancestral immune score** Gene set enrichment analysis of the ancestral immune score against Gene Ontology Biological Process terms. One row per tested GO:BP term, with enrichment score (ES), normalized enrichment score (NES), nominal and Benjamini-Hochberg-adjusted P-values, log2 error, gene-set size, and immune-class annotation. Two tabs (Homo sapiens, Arabidopsis thaliana). Related to Fig. 1D and 1G.

**Table S5. Single-cell viral response versus ancestral immune score** Single-cell transcriptional response to viral infection versus ancestral immune score. Per-gene differential expression (log fold change, FDR, and up/down/DEG calls) across five immune lineages and two viruses (SARS-CoV-2 and influenza A virus), paired with each gene’s ancestral immune score. Related to Fig. 2B.

**Table S6. SARS-CoV-2 versus IAV response of high-scoring genes** SARS-CoV-2 versus influenza A virus transcriptional response for high-scoring genes. Per-gene log fold change collapsed across immune lineages for each virus, for genes with ancestral immune score >0.1 and a significant differential-expression call, with per-virus significance, cross-tissue response direction, and interferon-stimulated-gene (ISG) status. Related to Fig. 2C.

**Table S7. Significant differentially expressed genes per overexpression candidate** Significant differentially expressed genes per overexpression candidate. Genes differentially expressed (DESeq2; Benjamini-Hochberg-adjusted P < 0.05 and |log2 fold change| ≥ 1) in each candidate overexpression relative to the BFP control, with base mean, log2 fold change, standard error, and P-values. Full unfiltered DESeq2 results (all genes × 44 contrasts) are deposited at [GEO/Zenodo accession]. Related to Fig. 2D–F and 3I.

**Table S8. Hallmark pathway enrichment per overexpression candidate** Hallmark pathway enrichment per overexpression candidate. Gene set enrichment analysis of MSigDB Hallmark gene sets for each candidate versus BFP, one row per candidate–pathway pair, with normalized enrichment score, per-candidate and global adjusted P-values, significance call, gene-set size, and leading-edge genes. Related to Fig. 2E.

**Table S9. Transduction efficiency and vector production of screen constructs** Lentiviral transduction efficiency and vector production for the overexpression-screen constructs in monocyte-derived dendritic cells, summarized per construct: percentage of BFP-positive cells by flow cytometry, lentivirus titer by p24 ELISA, and p24 expressed as a percentage of the BFP control. Related to Fig. 2F.

**Table S10. MAP3K15-driven CD86 activation is kinase-, domain- and paralog-specific** MAP3K15-driven CD86 activation in monocyte derived dendritic cells is kinase-dependent, domain-dependent and paralog-specific (flow cytometry; paralogs, N-terminal deletions and catalytic mutants). Two tabs: per-donor measurements (all readouts), and paired t-tests of CD86 mean fluorescence intensity (gated on BFP+ cells) versus the block reference, Fig. 3G.

**Table S11. iPLA2-VIA expression under cyclic-dinucleotide stimulation in Drosophila** iPLA2-VIA/Pla2g6 nucleotide stimulation in Drosophila. Normalized RNA-seq counts foriPLA2-VIA/Pla2g6 in Drosophila melanogaster and D. serrata, with (stimulated) and without (Tris vehicle) cyclic-dinucleotide treatment. Related to Fig. 3J.

**Table S12. iPLA2-VIA expression during viral infection in Drosophila** iPLA2-VIA/CG6718 expression during viral infection in Drosophila melanogaster (Affymetrix DrosGenome1 microarray reanalysis; probe 142906_at; MAS5 normalization). Two tabs: p(MAS5, log2, and fold versus Tris), and limma contrasts versus theTris-48h control (log2FC, fold change, average expression, t-statistic, and nominal/Benjamini-Hochberg-adjusted P-values). Related to Fig. 3K.

